# Disentangling Disease Signal from Confounding in Adaptive Immune Receptor Repertoire Diagnostics

**DOI:** 10.64898/2026.12.15.774348

**Authors:** Josua Stadelmaier, Vincent Van Deuren, Victor Greiff, Markus Kowarik, Encarnita Mariotti-Ferrandiz, Anastasia A Minervina, Sven Nahnsen, Mikhail V Pogorelyy, Puneet Rawat, Geir Kjetil Sandve, Asli Semerci, Ulrik Stervbo, Paul G Thomas, Gur Yaari, Gisela Gabernet, Pieter Meysman

**Affiliations:** Biomedical Data Science, Department of Computer Science, University of Tübingen, Tübingen, Germany; Quantitative Biology Center (QBiC), University of Tübingen, Tübingen, Germany; Institute for Bioinformatics and Medical Informatics (IBMI), University of Tübingen, Tübingen, Germany; Antwerp Unit for Data Analysis and Computation in Immunology and Sequencing, University of Antwerp (AUDACIS), Antwerp, Belgium; Antwerp Centre for Translational Immunology and Virology (ACTIV), Vaccine and Infectious Disease Institute, University of Antwerp, Antwerp, Belgium; Adrem Data Lab, Department of Mathematics and Computer Science, University of Antwerp, Antwerp, Belgium; Department of Pathology, Yale School of Medicine, New Haven, CT, USA; Department of Microbiology, Immunology and Transplantation, KU Leuven, Leuven, Belgium; University of Oslo and Oslo University Hospital, Oslo, Norway; Imprint Labs, LLC. New York, NY, USA; Hertie-Institute for Clinical Brain Research, University of Tübingen, Tübingen, Germany; Department of Neurology & Stroke, University of Tübingen, Tübingen, Germany; Materials Science and Nanotechnology Graduate Program, Bilkent University, Ankara, Turkey; David H. Koch Institute for Integrative Cancer Research, Department of Biology, Massachusetts Institute of Technology (MIT), Cambridge, MA, USA; Institute for Clinical Immunology, Marien Hospital Herne, University Hospital of the Ruhr-University Bochum, Herne, Germany; Berlin Institute of Health, Berlin-Brandenburg Center for Regenerative Therapies, and Institute of Medical Immunology, Charité – Universitätsmedizin Berlin, Corporate Member of Freie Universität Berlin, Humboldt-Universität zu Berlin, Berlin, Germany; Sorbonne Université, INSERM, UMRS959, Immunology-Immunopathology-Immunotherapy (i3), F-75005, Paris, France; Institut Universitaire de France, Paris, France; Vaccine and Infectious Disease Division, Fred Hutchinson Cancer Center, Seattle, USA; Department of Informatics, University of Oslo, Norway

## Abstract

Sequencing the adaptive immune receptor repertoire (AIRR-seq) provides a comprehensive view of an individual’s immune state. For this reason, considerable efforts are now directed toward developing a new generation of diagnostic tools that use machine learning (ML) to identify disease-specific patterns in AIRR-seq data. However, the experimental design of training datasets and the presence of confounding variables can introduce biases that models may exploit to predict disease states, through what is known as shortcut learning. While disease classifiers with high performance have been reported, it has not been thoroughly investigated whether their performance is driven by meaningful biological signal or by shortcuts arising from the experimental design.

In this study, we compiled AIRR classification studies that achieved high predictive performance and demonstrate that their models used confounding signals as shortcuts, limiting their generalization. We show that features impacted by technical biases, such as V-gene usage and sequencing depth, are exploited by state-of-the-art models, resulting in failure to accurately predict disease in evaluations where these confounders are absent. We also demonstrate that biological confounders, such as HLA alleles, cause frequent shortcut learning either through known associations with disease or experimental design issues. Evaluations on independent datasets confirmed limited transferability of the models affected by shortcut learning, even when the data contained a transferable, disease-specific signal.

Based on these findings, we provide vAIRRify, a Python package for disentangling disease-specific from confounding signals in AIRR-seq classification models, and put forward recommendations for developing reliable AIRR-based ML diagnostics for clinical use.

## Introduction

Adaptive immune receptor repertoires (AIRRs) hold immense promise for diagnostics as they capture immune memory, ongoing immune responses, and potentially vulnerability to infectious and immune-mediated diseases^1–3^. However, AIRRs are largely unique across individuals^4,5^, hindering the identification of common patterns and necessitating advanced analytical methods^6^. Machine learning has been applied to classify AIRRs according to their disease status, with several studies identifying disease-specific signals and obtaining highly performant classifiers^6–13^. However, these signals potentially comprise only on the order of a hundred immune receptors per million^13,14^, rendering their detection a true needle-in-a-haystack problem.

AIRRs comprise the collection of T-cell receptors (TCRs) and B-cell receptors (BCRs) displayed on the surface of an individual’s T and B cells. These receptors recognize foreign antigens and mediate the immune responses against them. TCRs and BCRs are generated through somatic recombination of gene segments (V(D)J recombination)^15^, which are selected from a pool of V, D and J genes. Random nucleotide deletion and addition at the junctions further contribute to diversity. The region spanning this junction is the complementarity-determining region 3 (CDR3), which shows the highest sequence variability in the receptor sequence. This process confers the exceptional sequence diversity needed to bind a wide variety of antigens. In B cells, further diversification occurs through somatic hypermutation and selection^16,17^, a process that increases the affinity of BCRs for their target antigen^18^.

AIRRs can be characterized by targeted amplification and sequencing of BCRs and TCRs, a method termed AIRR sequencing (AIRR-seq)^3,19^. Because AIRR-seq cannot capture every receptor present in an individual, it inherently provides a subsampled view of the underlying AIRR. Beyond this subsampling, AIRR-seq protocols themselves can introduce biases in the observed repertoire features^20,21^. Differential primer hybridization and amplification efficiencies can distort observed V-gene usage and clone frequencies^21,22^, and benchmarks have shown that amplification efficiency varies with GC content^22,23^. In RNA-based protocols, transcripts of different lengths - as is the case of TCR and BCR transcripts - differ in stability, adding a further source of distortion^24^. Unique molecular identifiers (UMIs) and similar techniques can mitigate amplification and sequencing errors, but they cannot recover sequences that fail to anneal to primers or amplify poorly and are therefore not sequenced.

Biases can occur even when samples are processed with the same library preparation and sequencing protocol^20,25^. Repertoire properties, such as clonal abundance and repertoire diversity can be affected by the number of T and B cells recovered per sample and the sequencing depth, because receptors present at low frequencies drop out of the observed repertoire^26^. Similarly, the observed V-gene frequency can be affected, since rare V genes are detected only at sufficient depth. Further variation is introduced by other sample-preparation variables, such as the person performing library preparation, and by differences in cell composition across samples. The resulting variation can be difficult to disentangle from a biological disease-specific signal^27^.

Besides technical biases, AIRRs are shaped by both genetic and environmental factors^28–30^. Genetic factors influence the baseline composition of TCRs and BCRs in each individual^31^, while immune exposures drive the proliferation and clonal expansion of T and B cells specific to particular antigens^32,33^. When repertoire-shaping factors confound the disease states, they may be exploited as predictive features by disease classification models (Fig. 1). One genetic factor known to influence the TCR repertoire is the human leukocyte antigen (HLA) genotype^34–36^. In diseases with HLA-associated risk such as type 1 diabetes (T1D)^37,38^, and other autoimmune diseases^39^, a model might learn to detect risk-associated HLA alleles from the TCR repertoire, capturing disease susceptibility rather than disease-associated TCR sequences. This has been shown for celiac disease prediction based on TCR repertoires, where most of the predictive signal vanished when controlling for the HLA-DQ2.5 allotype^40^. A comparable problem arises for infections with an uneven geographic distribution, such as human immunodeficiency virus (HIV)^41^, or persistent cytomegalovirus (CMV) infection^42^. Such infections shape exposure history^13^ and, together with geographically associated HLA allele frequencies^43^, allow a model to reach high accuracy by recognizing repertoire patterns correlated with a subject’s geographic origin rather than the disease. Such geographic signal, however, would not transfer to a diagnostic setting.

**Figure 1.**
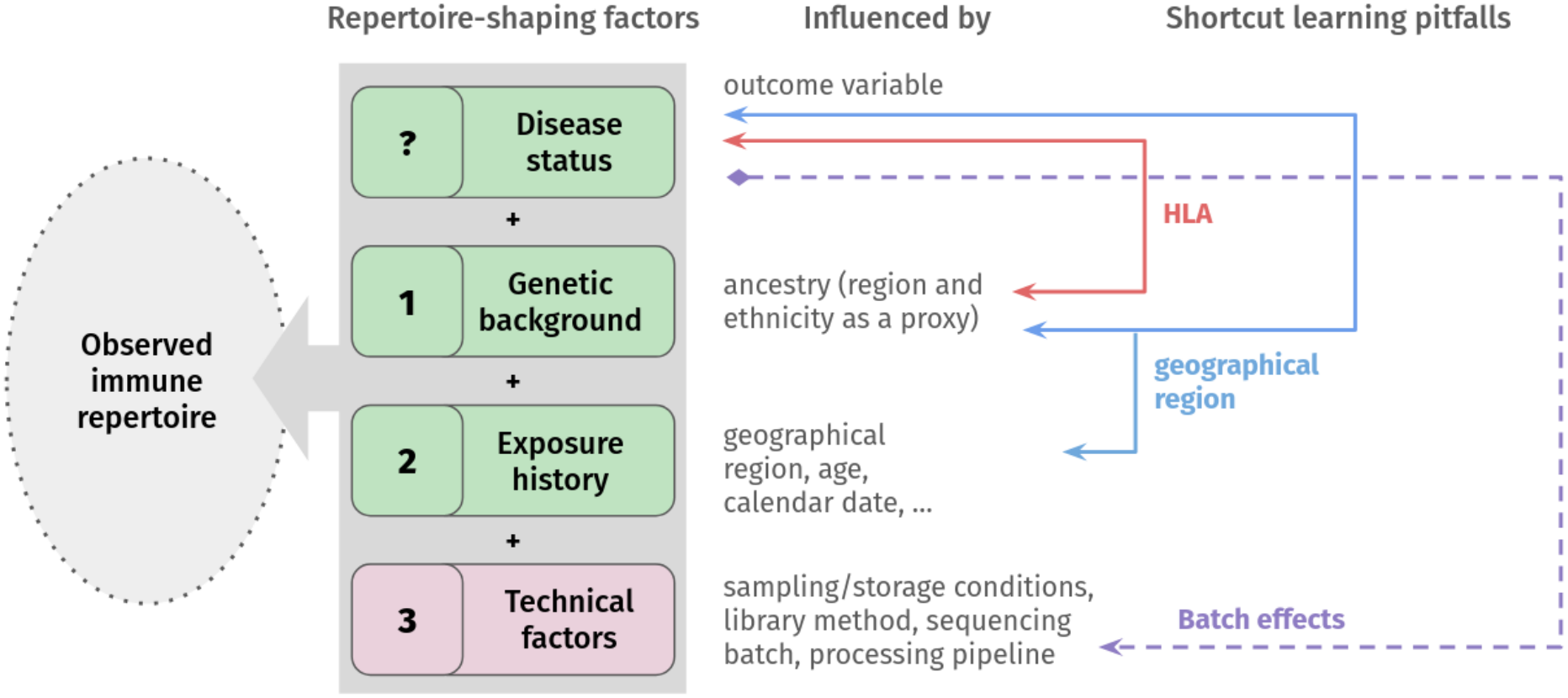
Schematic representation of repertoire-shaping factors and shortcut learning pitfalls in the context of disease predictors. In addition to the ground-truth disease-specific effect, the observed immune repertoire space is shaped by three key factors. They include the genetic background and the exposure history as biological factors (green), which determine the presence and absence of specific immune receptors in an individual through negative and positive selection, and technical factors (pink), which determine which and how many receptors will be sequenced and observed. If these factors are confounded with the disease status, they can introduce shortcut learning pitfalls. Examples of these are given on the right side with arrows connecting the contributing factors.

Studies integrating multiple datasets often perform comparisons between healthy and diseased repertoires, without explicitly investigating whether technical biases or other confounding factors are driving prediction rather than biological disease-specific signals^7,44–47^. Any systematic differences in technical biases or confounding factors might lead to an observable change in the AIRR composition that can potentially be orders of magnitude larger than the actual disease-specific signal. Whenever these biases are correlated with the labels used for the prediction task (e.g. disease), these can lead to so-called shortcut learning opportunities that machine learning models are typically able to exploit to achieve high label classification performance^48,49^, without detecting relevant biological signals or being able to generalize to new repertoires.

Shortcut learning is already recognized as a major obstacle to developing reliable learning-based diagnostic models in medical imaging^48,50,51^. There, reliance on features such as laterality markers in chest radiographs, whose appearance varies by institution and imaging protocol and can therefore track the data source rather than the patient, can be detected with feature attribution techniques and clearly classified as technical artifacts^51^. Confounding signal in AIRR-based predictors is less interpretable, since repertoire features such as V-gene frequency can be shaped both by confounding and disease-specific factors. Receptor sequence-level analysis offers little additional resolution, since the disease-associated receptors that would serve as ground truth are usually unknown.

Here, we identified several studies that aggregated AIRR-seq datasets from separate batches and built disease classifiers but did not investigate possible shortcut learning by the models^7,44–47^. We then selected three high-performing classifiers from a recently published study^7^ that address a multi-class diagnostic task using BCR and TCR repertoires combined from several internal and publicly available datasets. The authors released the data and code from that study openly, which enabled an independent evaluation of whether the models employ shortcut learning for predictions. Besides covering both BCR and TCR repertoires, the three classifiers also provide a good representation of the main approaches taken to this task: learning disease-specific repertoire-level characteristics (model 1), identifying clusters of disease-associated sequences (model 2), and aggregating protein language model sequence features into repertoire-level predictions (model 3)^6^. The authors investigated whether biological variables, such as age, sex, and ethnicity, influence classification performance, but biases arising from the combination of datasets generated in different batches remain a concern^52^.

We evaluated whether aggregated immune receptor sequencing datasets from different sequencing batches contain dataset-dependent biases that influence diagnostic machine learning classifiers. Specifically, we asked whether simple features derived from batch-dependent factors unlikely to be disease-relevant suffice to classify repertoires by disease status, and whether diagnostic models exploit such biases as shortcuts rather than learning disease-associated immune repertoire signals. We then tested model generalizability on independent external datasets. This investigation revealed underappreciated biases in immune receptor sequencing data with substantial impact on the diagnostic machine learning classifiers. We therefore provide both an example of the evaluations needed to ensure that models trained on immune repertoires capture true biological signals rather than batch effects, and release vAIRRify, a Python package that makes these evaluations straightforward to apply. Such evaluation will be critical if AIRR-seq-based machine learning is to fulfill its diagnostic promise and reach clinical translation.

## Results

### Dataset source is the largest source of variance in BCR and TCR repertoires

We identified studies that built ML models for disease classification using AIRR-seq data combined from different dataset sources, that did not investigate possible shortcut learning effects^7,44–47^. We then selected three recently published models (Mal-ID models 1-3)^7^, which were trained on BCR and TCR repertoires, and the Mal-ID metamodel combining the prediction scores for all six models (models 1-3 trained on BCR repertoires, models 1-3 trained on TCR repertoires). The authors shared the training data and code publicly, allowing us to probe for dataset-dependent biases. We investigated the largest contributors to the variance in the BCR and TCR AIRR-seq datasets used for training these models. This analysis aims to investigate the contribution of biological variation - explained by the disease state or covariates such as ancestry, sex, and age - and variation driven by technical factors such as library amplification protocol and sequencing depth. Identifiers linking samples processed together in the same library preparation and sequencing run were only partly available, but the datasets comprise studies performed independently, so we treated each study as a separate batch (Supplementary Fig. 1).

We performed principal variance component analysis (PVCA) and principal component analysis (PCA) of the TCR beta chain and BCR heavy-chain V-gene usage in each repertoire (Fig. 2). PVCA attributed 19% of the variance in BCR V-gene usage and 64% of the variance in TCR V-gene usage to the study source (batch), making it the largest contributor among all available metadata variables. In contrast, disease was attributed 12% of BCR V-gene usage and 41% of TCR V-gene usage variance. Adding disease to demographic and batch information increased the explained variance by 2 percentage points for BCR and 3 percentage points for TCR V-gene usage, indicating strong confounding of disease with the covariates. PCA loadings showed that several V genes drive variation across samples, consistent with technical differences in amplification and sequencing efficiency (Fig. 2C). TCR repertoires from pediatric cohorts clustered at high PC1 and PC2 values. The key driving V-genes were not those with common germline-driven population variability^53^. While age-associated differences in TCR beta V-gene usage have been previously reported^54^, confounding of age groups with batches in this dataset did not allow us to distinguish the contributions of age and technical factors to the clustering. Similarly, batch is also confounded with ancestry. For example, 92% of TCR repertoires from individuals of African ancestry came from the HIV study (Supplementary Fig. 1). In batches containing both healthy and diseased individuals, such as in the HIV study, repertoires clustered together regardless of status, indicating that the observed skew in the other cases is likely batch-dependent and not disease-dependent. Overall, the PCA and PVCA analyses identified study source (batch) as the largest contributor to V-gene usage variance, exceeding any biological variable, even though all samples derive from the same tissue (PBMC or whole blood) and were processed using the same library preparation protocol.

**Figure 2.**
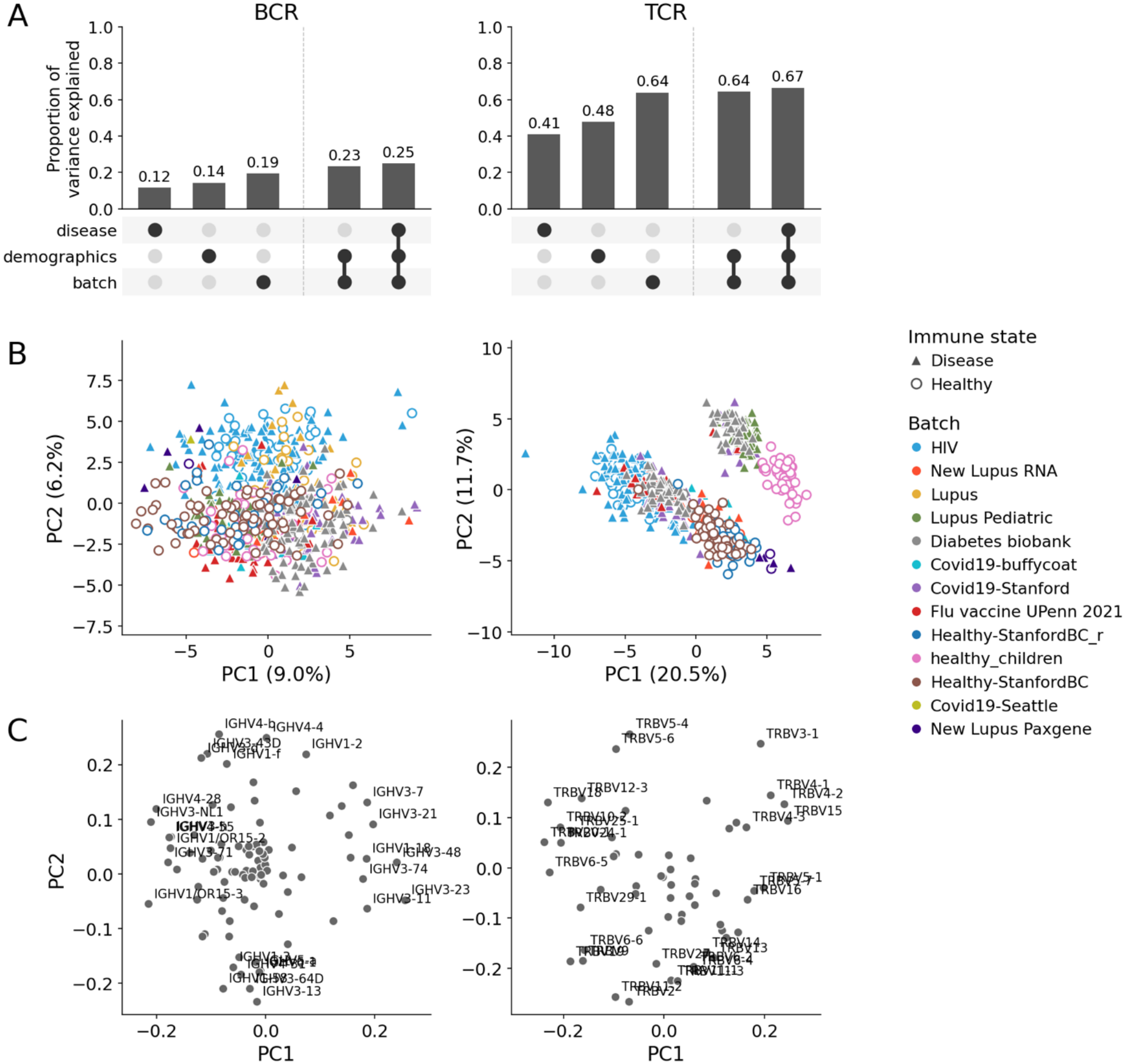
Quantification of the main sources of variation in BCR and TCR V-gene usage of the Mal-ID datasets. **A**. Proportion of the V-gene usage variance explained by repertoire metadata variables, obtained with a Principal Variance Component Analysis (PVCA). The upset plot indicates which variables were included in the model. “disease” represents the six immune states, “demographics” comprises age, sex, and ancestry, with “age” being the discretized age in intervals of 10 years. “batch” indicates the study of origin for each sample as shared by the authors. **B**. Principal component analysis (PCA) of the BCR heavy chain and TCR beta chain normalized V-gene counts per repertoire. **C.** PCA loadings projection.

### Features affected by confounding factors allow high disease classification performance

Given that dataset source was the largest source of variance, we asked to what extent such biases permit shortcut learning. To address this, we built classification models whose features were general repertoire properties likely affected by technical biases. These features include repertoire size (number of unique TCRs), sequencing depth, V- and J-gene distribution, and averages of TCR properties such as CDR3 length and number of NP nucleotide additions or deletions. We focused this analysis on the TCR datasets, which showed the stronger biases.

We trained a random forest model on 740 features to classify TCR repertoires according to their disease status, using the same train/test split as the original publication^7^. This allows direct comparison between the performance of classification based purely on general repertoire properties versus the wider range of signals that can be captured by a specialized model. For every disease, the random forest model resulted in a higher cross-validation area under the receiver operating characteristic curve (AUC) value than the models 1-3 (Fig. 3A). Applying feature attribution analysis with Shapley additive explanations (SHAP) across all six models revealed that sequencing depth (total clonotype read count) was among the most important features for five disease classifiers (Supplementary Fig. 2). Focusing on the influenza vaccination predictor, sequencing depth combined with TRBV7-8 usage alone almost perfectly separated influenza from other biological states (AUC = 0.98; Fig. 3B-C), and the values of the most important features varied with batch (Supplementary Fig. 3). These observed differences are difficult to explain solely through known biology and were likely due to differences in sequencing library preparation. Overall, this suggests a substantial nested bias between the batches and the diseases, which can be captured by a simple classifier using general repertoire features.

**Figure 3:**
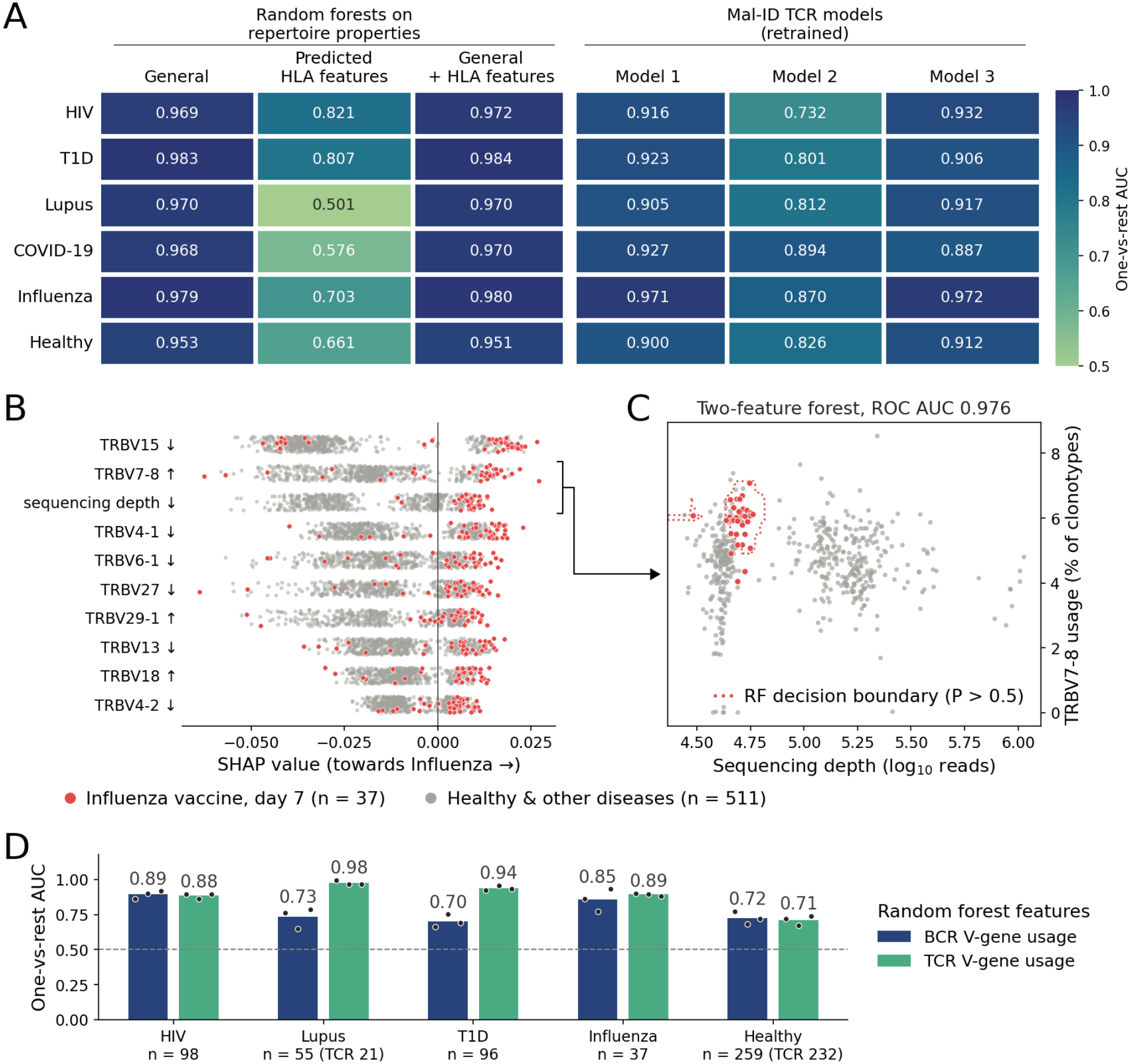
Disease prediction based on general repertoire features. **A.** Area under the ROC curve (AUC) values for a random forest classifier trained on general repertoire properties, HLA features, or a combination of both, compared to AUC values of models 1-3**. B.** Feature attribution for influenza classification. Shapley additive explanations (SHAP) summary plot showing the top 10 most important features, which are ranked by mean absolute SHAP value. Red points represent the SHAP values for influenza repertoires. **C.** Scatter plot displaying repertoire-level values for the second and third most important features identified in B, with coloring as in B. The dotted line marks the mean out-of-fold random forest decision boundary. **D.** Disease prediction performance of baseline models on healthy repertoires and disease repertoires from mixed-label batches. The models were trained on healthy repertoires only with a label definition that encourages shortcut learning through batch identity. The day 0 samples of the influenza batch were included as healthy repertoires here.

We further assessed whether technical or confounding signals alone can classify repertoires according to their batch of origin. For this, we trained random forest models on repertoires of the healthy class only using V-gene frequencies as features. We assigned the label “healthy” for repertoires from healthy-only batches, and the respective disease label for repertoires coming from a batch including both healthy and disease repertoires. This encourages the model to use batches as a shortcut for the disease prediction since healthy repertoires do not contain disease signal. Then we applied the models to classify all healthy repertoires and disease repertoires from mixed batches (containing healthy and disease samples) according to their disease status. AUC values between 0.70 and 0.98 were obtained for all disease states (Fig. 3D). This indicates that non-disease related signal, due to technical or confounding variables, can be learned from V-gene frequencies and shows high predictive power in this cohort.

The impact of HLA on the TCR repertoire is an added complexity. TCRs bind preferentially to certain HLA alleles, and HLA types can be predicted from TCR repertoires^34,35,55^. In addition, certain diseases have known HLA associations, in particular autoimmune disorders. For this reason, it is worth investigating whether part of the classification signal merely captures HLA associations in the dataset as an additional confounder beyond the previously mentioned general repertoire properties, rather than identifying a true disease-specific TCR signal. The HLA genotypes of the included subjects were unknown. However, the HLA signal in the TCR space is sufficiently strong to predict this genotype with high accuracy. Therefore, we trained a disease classifier that obtains as input the predicted HLA allele labels, as inferred by TCR2HLA^35^ (Fig. 3A). Among the disease classes, the HLA feature baseline predicted HIV most accurately with 0.82 AUC. The most important HLA features by SHAP feature attribution were HLA DPA1*01:03+DPB1*04:01, DQA1*03:01+DQB1*03:02, and A*02:01, all negatively predictive and associated with people of European descent (Supplementary Fig. 4). Conversely, the top positively predictive feature was HLA-A*23:01, which is enriched in African populations (Supplementary Fig. 4). Notably, these alleles have not been directly associated with HIV susceptibility, control, or protection, but most individuals with African ancestry in this dataset came from the HIV study. Collectively, this indicates that the signal that TCR2HLA captured in the TCR repertoire can be used to separate some of the disease types in this dataset. This predictive signal in HLA alleles was likely introduced by how cohorts were recruited geographically.

### Shortcut learning drives performance in state-of-the-art disease predictors

To assess how immune repertoire classifiers are impacted by batch-associated signals, we compared model performance on samples with different disease status from the same batch (within-batch) and from different batches (across-batch). If a repertoire classifier uses batch-associated signals as shortcuts for predicting the labels, classifier performance estimates can be inflated in the across-batch evaluation, while the within-batch evaluation is invariant to such shortcuts. For this analysis, we retrained models 1-3 and the metamodel based on the shared public code and datasets, since the trained models were not published by the authors. We focused on HIV, T1D, influenza vaccination, and lupus classification, since for COVID-19 there was no batch containing both disease and healthy repertoires. To obtain prediction scores for a disease vs. healthy evaluation, the model score corresponding to the respective disease was selected from the multiclass metamodel output.

For all four diseases and for both receptors, the within-batch metamodel AUC values were lower than the corresponding across-batch values (Fig. 4A). For lupus, the within-batch performance fell to 0.75 and 0.59 AUC in the two mixed-label BCR+TCR batches, compared to the 0.98 AUC across-batch performance. For influenza vaccination prediction, the within-batch performance was 0.81 compared to 0.97 across batches. The drop was consistently larger for TCR than for BCR models, most markedly in the HIV mixed-label batch, where the TCR metamodel performance dropped from 0.90 AUC (across-batch) to 0.61 AUC (within-batch), in lupus prediction with a drop from 0.93 AUC to 0.36 AUC in mixed-label batch 2, and in influenza vaccination classification with a drop from 0.91 AUC to 0.58 AUC, which includes a below-chance AUC in one test fold.

**Figure 4:**
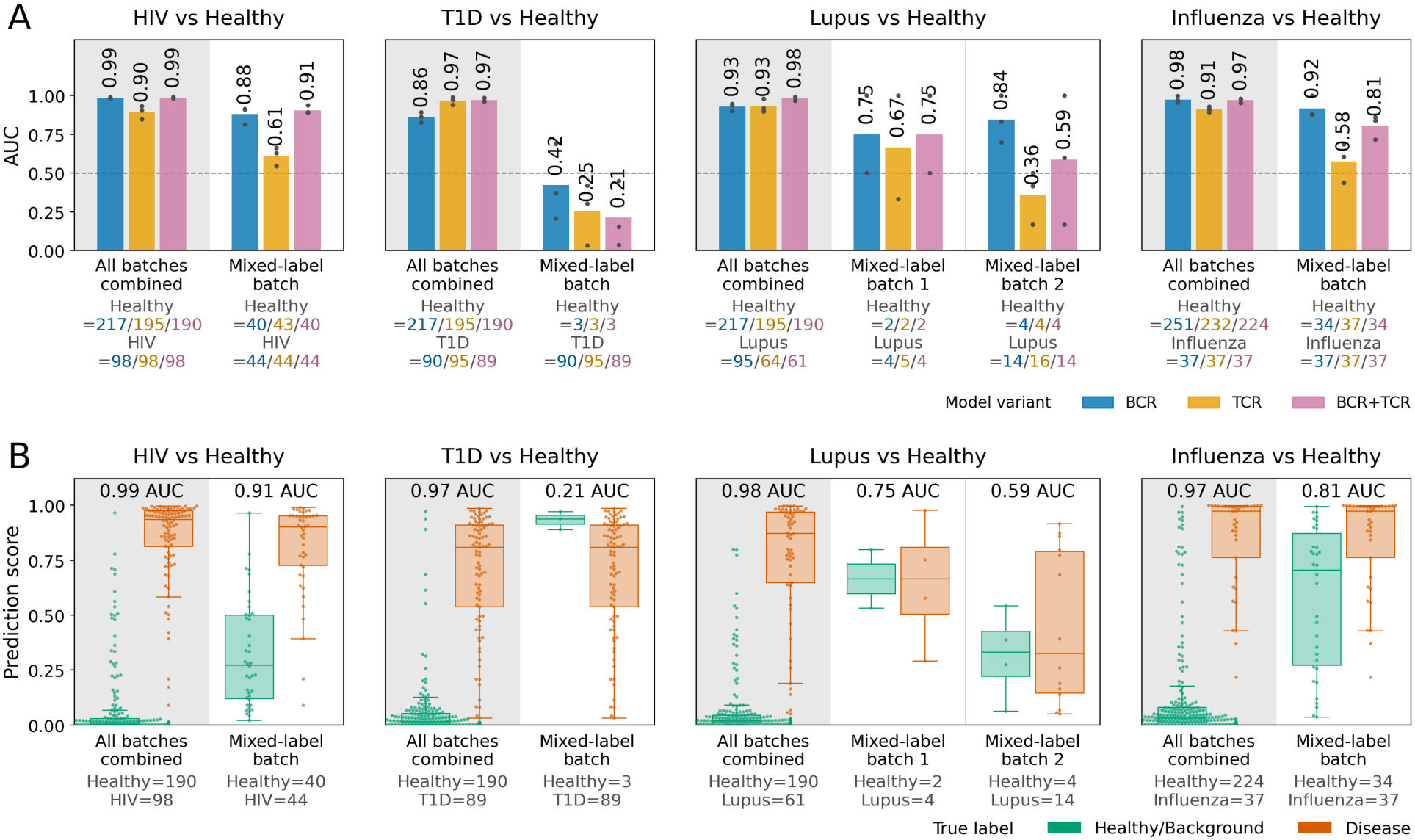
Metamodel performance across-batch and within-batch evaluation. **A.** ROC AUC values averaged over three folds with dots showing per-fold ROC AUC. The left column in each plot (grey-shaded) shows the across-batch evaluation with all batches combined, representing the one-vs-one evaluation setting of the original Mal-ID publication. The other columns contain the within-batch evaluation of mixed-label batches, representing performance estimates that are robust to batch shortcuts. Sequencing run ids were available for the HIV study and treated as batch. **B.** Prediction scores of the BCR+TCR Mal-ID metamodel with predictions from all three folds merged and ROC AUC values computed as in A. The columns are analogous to A and the AUC values correspond to the respective bars for BCR+TCR in A. In the influenza vs. healthy evaluation, the within-batch healthy repertoires were samples from day 0 of the vaccination study. These samples were not used in training.

Prediction score distributions showed a matching pattern (Fig. 4B). Healthy repertoires from all batches combined had scores close to zero, as expected for the negative (healthy) class, whereas those from mixed-label batches scored a median of 0.27 for HIV, 0.71 for influenza, and for T1D and lupus, they scored at or above the level of the disease repertoires (Fig. 4B). The lupus-only cohort contributed most of the lupus repertoires in the across-batch setting and consisted of pediatric patients, while the mixed-label lupus batches were adults who had received pre-treatment. The T1D mixed-label batch only contained three healthy repertoires, limiting generalizable conclusions. Still, these three had the highest prediction error of any healthy sample, scoring above all healthy repertoires from single-label batches, and the classifier could not separate them from the disease repertoires in the same batch (Fig. 4B).

The models 1-3 were all individually affected by the within-batch performance drop (Supplementary Fig. 5), while BCR model 3 reached a 1.0 AUC on lupus mixed-label batch 1, which comprises four lupus and two healthy repertoires.

Together, these results indicate that a substantial part of the performance reported for state-of-the-art AIRR-seq classifiers reflects batch-associated signal rather than disease-associated immune signal. Within-batch evaluation therefore provides a more realistic estimate of what these models would achieve in a clinical setting, where the batch-related shortcut is not available.

### Limited transfer of repertoire classification signal to independent datasets

To assess the robustness of the models to other datasets, we evaluated their performance on three independent public AIRR datasets covering healthy subjects, SARS-CoV-2-infected individuals^56^, lupus patients^57^, and T1D patients^11^.

First, we obtained a longitudinal COVID-19 TCR dataset by Milighetti et al.^56^, comprising repertoires from 40 individuals who tested PCR-positive for SARS-CoV-2 during the study and 6 who remained PCR-negative throughout. Samples were collected at baseline, weekly for the following four weeks, and again at 12-15 weeks. TCR alpha and beta chains were sequenced from cDNA using a bulk sequencing protocol with unique molecular identifiers (UMIs) to correct sequencing errors.

We first evaluated disease classification, considering as Healthy/Background all baseline samples from subjects that were PCR-negative at baseline (n=18), and as COVID-19 one sample per subject within 1-4 weeks after the first positive PCR, for subjects that were not already part of the Healthy/Background set (n=23). Models 1-3 and the metamodel reach AUC values of 0.37 to 0.59, close to chance and well below the 0.92 to 0.99 AUC obtained on the original dataset (Fig. 5A). When assigning disease labels based on the class with maximum prediction score, the accuracy ranged from 0% to 56.1% for models 1-3 and was 29% for the metamodel, with lupus as the most frequently predicted class (Supplementary Fig. 6B).

**Figure 5:**
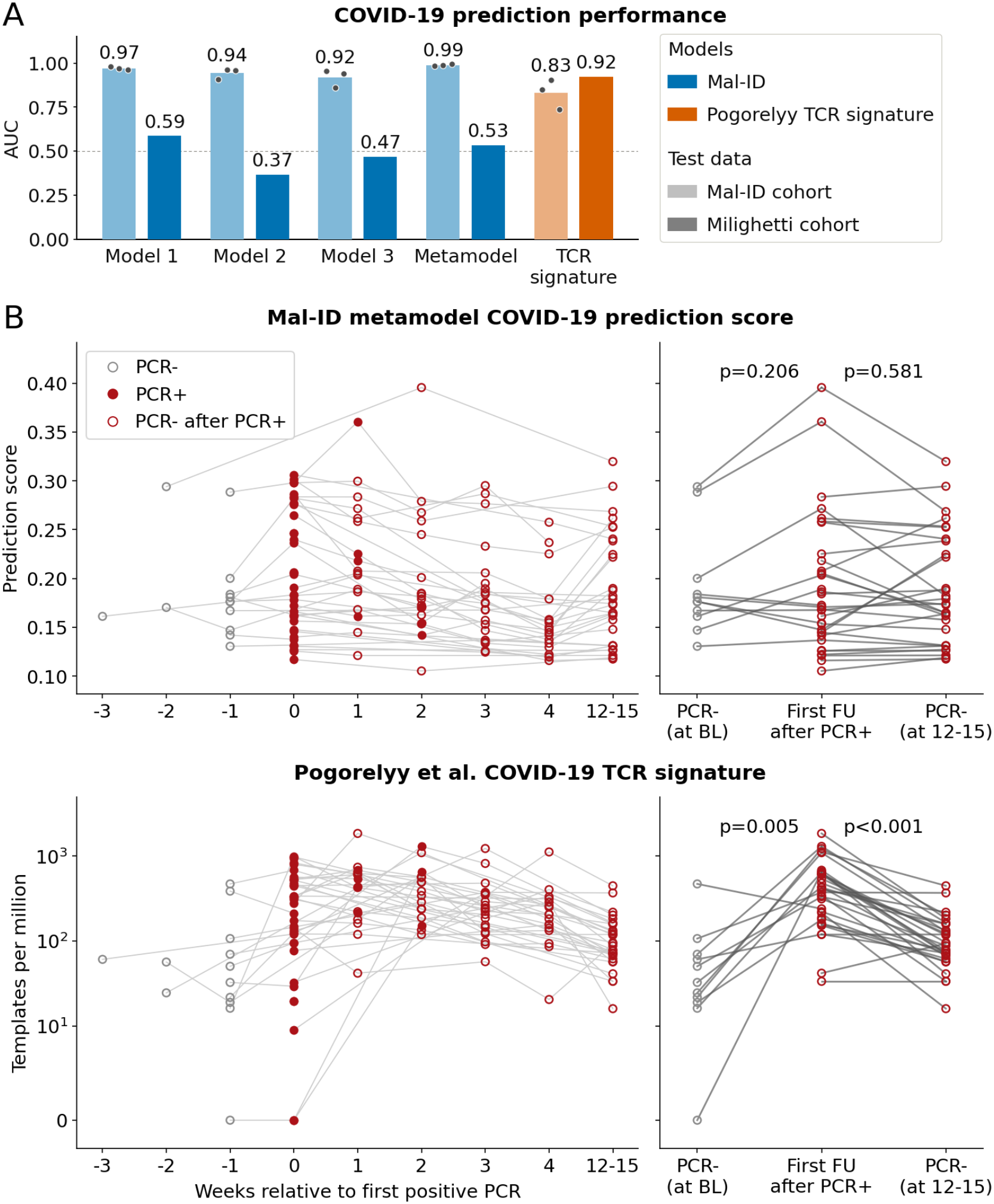
**Evaluation of the Mal-ID TCR models on the longitudinal COVID-19 cohort**^56^ **and comparison to a COVID-19 TCR signature. A.** Disease vs. healthy prediction performance of Mal-ID model COVID-19 scores compared to counting COVID-19-enriched TCRs identified by Pogorelyy et al.^60^. As reference, the cross-validation test performance on the Mal-ID training cohort is shown in light colors. **B.** The left side shows Mal-ID COVID-19 prediction score and TCR signature trajectories over time. The right plots contain a selection of samples that allow for a statistical analysis of a per-subject increase in COVID-19 markers from a PCR-negative state at baseline (BL) to an infected state at a follow-up (FU) time point (n=11 pairs) and a decrease from the infected to the recovered state after 12-15 weeks (n=30 pairs). P-values obtained using a two-sided Wilcoxon-signed-rank test.

Since COVID-19-enriched TCRs with specific signatures in the alpha^58,59^ and beta chains^60^ have been reported, we compared the model COVID-19 prediction scores with the normalized counts of such TCRs in the Milighetti et al.^56^ repertoires, which were not included when defining the signatures. The TCR signature counts separated COVID-19 from healthy repertoires with 0.92 AUC, substantially higher than the close to chance performance of models 1-3 and the metamodel (Fig. 5A). The TCR signature achieved 0.83 AUC on the Mal-ID training data, indicating that the disease-specific predictive signal was also present in this cohort, yet the Mal-ID models did not capture it.

The longitudinal design of the COVID-19 dataset allows an analysis of how per-subject prediction scores change from an uninfected state through acute infection to convalescence. We selected the 40 individuals with at least one positive SARS-CoV-2 PCR and assigned disease labels at each time point by the maximum metamodel score (Supplementary Fig. 7). Only 2 of the 40 trajectories contained both Healthy/Background and COVID-19 labels, and in both the final convalescent time point was predicted as lupus or COVID-19. The remaining 38 lacked the Healthy/Background or COVID-19 label, with no consistent order of transitions. Thus, the predicted labels did not reflect the course of COVID-19 infection. The predicted COVID-19 scores also did not follow the expected trend, with no significant differences in scores between the uninfected or the convalescent states and the acute infection state (Fig. 5B, Supplementary Fig. 8). In contrast, the normalized counts of TCRs with the COVID-19 signature significantly increased from the uninfected to the acute infection state and decreased again at convalescence (Fig. 5B), demonstrating that the dataset indeed contains a relevant biological signal. On healthy controls from the same cohort, this pattern was not visible, confirming that it is not caused by a longitudinal batch effect (Supplementary Fig. 9).

We additionally evaluated models 1-3 and the metamodel on an external dataset^57^ comprising BCR repertoires from 5 lupus patients and 7 healthy controls, generated with a library preparation protocol similar to that used for the training data. For the binary lupus versus healthy classification task, the metamodel achieved a 0.80 AUC and model 3 a 0.83 AUC, while model 1 performed at chance level (0.49 AUC) and model 2 scores were inversely correlated with the labels, leading to a 0.20 AUC (Fig. 6A). Considering the multi-class model scores, the accuracy was between 10% and 50% for models 1-3 and reached 60% for the metamodel (Fig. 6B).

**Figure 6.**
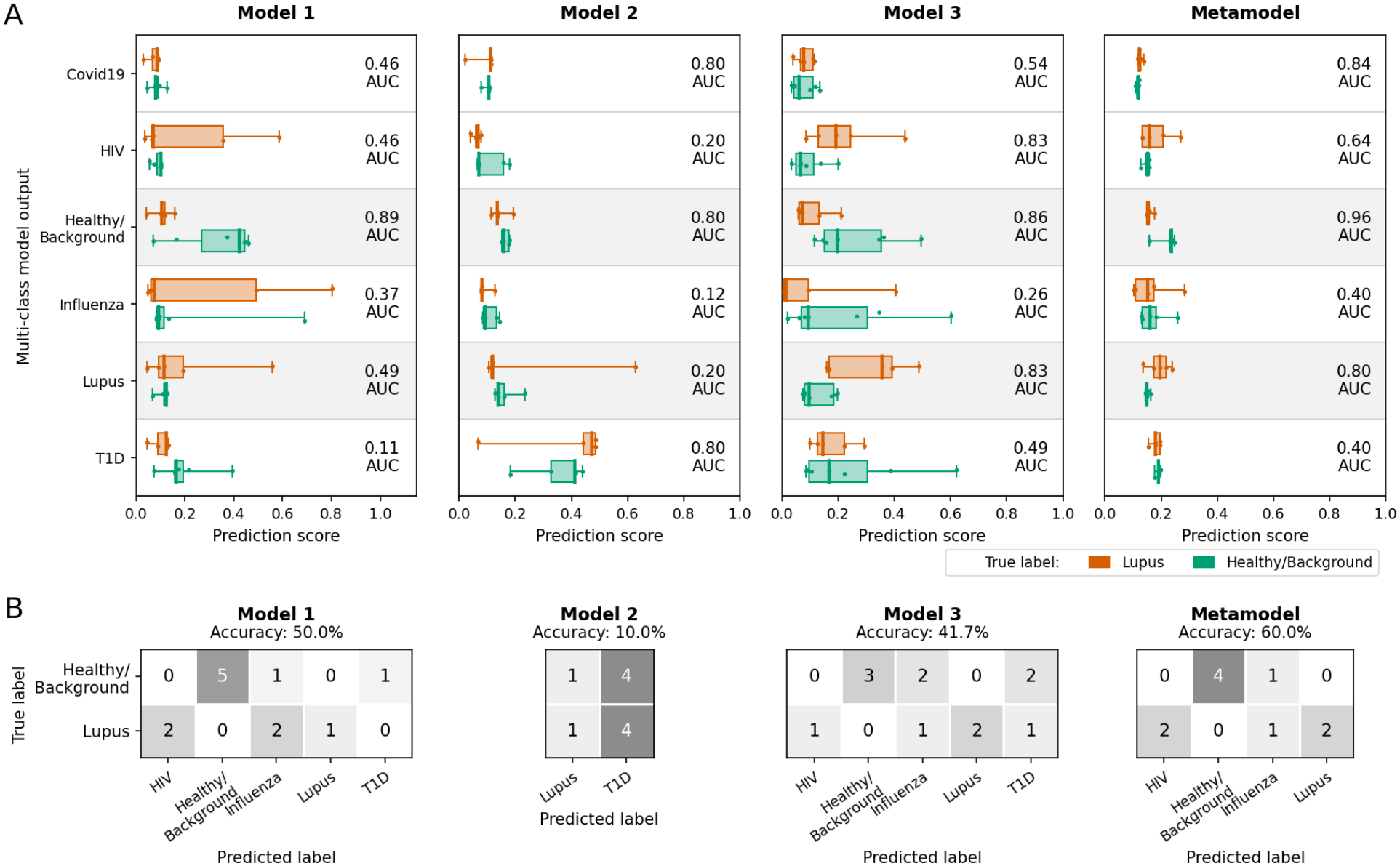
Evaluation of the models 1-3 and the metamodel on an independent BCR-only lupus cohort. **A.** Distribution of model prediction scores. As Mal-ID is a multi-class model, each repertoire is scored for each of the six model prediction classes (rows). The scores in grey-shaded rows match the semantics of a lupus vs. healthy predictor. **B.** Confusion matrices obtained by taking the class with maximum prediction score for each repertoire, while ignoring abstained repertoires when Model 2 or the Metamodel is applied.

To test whether disease prediction generalizes to data obtained with a different sequencing protocol, we evaluated the models on T1D and healthy TCR repertoires from Rawat et al.^11^, sequenced with the Adaptive Biotechnologies immunosequencing assay^22,61^. For a setup comparable to the training datasets, we selected T1D and control samples from Cohort 1, giving 421 T1D and 188 healthy repertoires as input to the TCR model.

In the binary classification setting, all T1D model scores resulted in AUC values around 0.5, representing random performance (Supplementary Fig. 10A). Similarly, there was no disease signal visible in the multi-class predictions, with over 98% of all repertoires predicted to come from a single class (COVID-19 or lupus) in models 1-3, resulting in an accuracy of at most 1% (Supplementary Fig. 10B). The predictive signal therefore does not transfer to repertoires obtained with the Adaptive protocol.

The three external evaluations indicate that the predictive signal learned from the aggregated training data transferred poorly to independent cohorts, as only the lupus BCR models showed a limited transferable signal. The fact that the COVID-19 TCR signature recovered the expected biological pattern in the same repertoires confirms that this failure reflects the models rather than an absence of disease signal in the data.

### Benchmarking models on an independent type 1 diabetes TCR cohort shows predictive signal based on age and HLA

Because the Rawat et al.^11^ cohort was sequenced with different protocols, the failure to transfer could reflect protocol incompatibility rather than the absence of a learnable signal. We therefore retrained the models on part of the Rawat data and evaluated them on a held-out set, removing the protocol difference between training and evaluation. The Rawat dataset provided rich metadata on demographics and HLA typing to further investigate the presence of confounding signals. We partitioned the Rawat et al.^11^ dataset into training (80%) and test (20%) sets by stratified random sampling based on HLA class II haplotypes associated with T1D^37,38^. On these splits, we trained models 1-3 and the metamodel, together with three baseline models (Fig. 7): a random forest baseline using TCR-inferred HLA features, a variant with the general repertoire features described above, and a variant that combines the HLA and repertoire features. As the distribution of HLA-alleles and age is uneven between T1D cases and controls (Supplementary Fig. 11A), we included a baseline model using age and HLA types as features (Supplementary Note 1). We also included DeepRC^62^ in the comparison, a representative model using attention-based multiple instance learning that has been previously applied to T1D prediction^11^.

**Figure 7:**
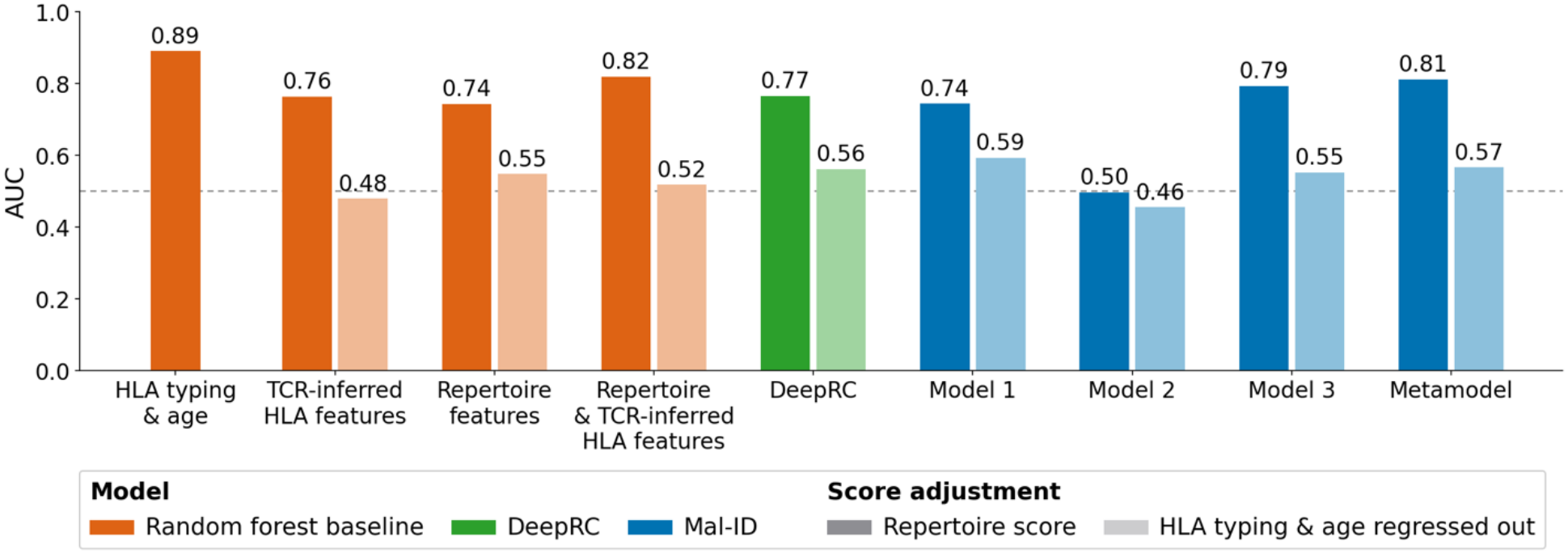
**ROC AUC test performance of baseline models, DeepRC, and Mal-ID on the T1D data from Rawat et al.**^11^ All models were trained on binary T1D vs healthy prediction using training data from Rawat et al.^11^ The bars in light colors show the AUC values of the prediction score residuals after regressing out the signal of the HLA typing & age baseline.

While the models reached AUC values up to 0.82, the HLA type and age baseline model performed best (0.89 AUC), indicating that the signal captured by the models might be HLA and age related. We estimated the predictive signal that remains after regressing out the HLA type and age covariates (Supplementary Note 1). After regressing out the two covariates, the models showed a performance between 0.46 and 0.59 AUC. In the complementary analysis, combining the model predictions with the HLA and age baseline did not further improve performance beyond the baseline (Supplementary Fig. 11B). Further analyses confirmed that regressing out the HLA types alone can already account for a drop in AUC to 0.47–0.62 in all evaluated models (Supplementary Fig. 11B). The baseline with TCR-inferred HLA features showed the strongest drop after regressing out the HLA types with no signal (0.53 AUC) remaining. The HLA component also explained most of the variance in an approximation of the prediction scores using a linear model of HLA score and age, confirming that this baseline indeed extracted HLA-associated factors from the repertoires. For the other models, the attribution of prediction score variance to HLA score and age was typically more balanced (Supplementary Fig. 11C).

These results confirm that there is a predictive signal in this cohort. It is however confounded by genetic risk factors of the HLA and age of subjects. Such shortcuts can be picked up by immune repertoire models, and on this cohort, these models did not learn signals beyond what can already be explained with HLA types and age.

## Discussion

In this study, we demonstrated that confounding factors can skew immune repertoire datasets in non-obvious ways, and that disease classifiers exploit these factors for prediction, a phenomenon known as shortcut learning. Consistent with this, the evaluated classifiers largely failed to generalize to independent cohorts. Shortcut learning is a known challenge for the clinical translation of machine learning models in areas like medical imaging^48,50,51^. In the AIRR-seq field, however, many published AIRR-based disease prediction studies have not systematically assessed or accounted for shortcuts^7,44–47^. Disentangling the factors that shape an immune repertoire is challenging (Fig. 1). Disease-associated receptors can occur in very low frequencies in a repertoire, and the disease-causing receptors are often unknown, limiting ground-truth validation of a learned signal.

In the Mal-ID training dataset, the confounding factors are strongly intertwined with disease categories. TCR repertoires clustered by study and age in the V-gene PCA and most of the TCR repertoires from individuals of African ancestry came from one study (Supplementary Fig. 1). Disease added only 2-3 percentage points of explained variance in the PVCA on top of demographic and batch variables, indicating almost complete confounding of disease with batch and demographic covariates (Fig. 2A). Among these covariates, the batch variable was attributed the single largest contribution to the variance in V-gene usage, exceeding any tested biological variable (Fig. 2A). This points to a batch-related signal, which may be technical, arising from library preparation and sequencing, but may also result from the selection of cohorts that make up each batch in the study design. Indeed, batch effects are a widely recognized issue in other omics fields^63–65^. Such batch-related signals alone already support high classification performance: Random forest models trained on V-gene usage of healthy repertoires with a label definition that encourages shortcut learning through batch identity predicted disease labels with AUC values between 0.70 and 0.98 (Fig. 3D). This shows that such technical or study-design imposed signals can be extracted from V-gene frequencies alone, which are typically accessible to immune classification models. Indeed, within-batch evaluation confirmed that all three analyzed models and the metamodel exploit batch-related shortcuts: for the BCR+TCR metamodel, the lupus prediction AUC fell from 0.98 across batches to 0.75 and 0.59 within the two mixed-label batches, and the TCR metamodel dropped from over 0.90 AUC across batches to chance level within-batch performance in some cases (Fig. 4A).

While disentangling the batch-related signal into pure technical and other study design-related signals is difficult on the Mal-ID cohort, we provided both evidence for instances where technical signals are predictive and instances where study design-related signals concerning the genetic background and other demographics were used as shortcuts. In the PVCA, batch explained more variance than the demographic covariates, which points towards technical biases. Indeed, technical features such as sequencing depth were identified as predictive by feature attribution on baseline models using general repertoire properties. For example, the baseline model for detecting influenza vaccination achieved 0.98 AUC using only sequencing depth and the frequency of one V gene as features (Fig. 3C).

The demographic, geographical, and genetic background of each batch is determined by the study design and can also offer shortcut learning opportunities, especially in TCR repertoires, where HLA types can be directly linked to the occurrence of specific receptors^34,35,55^. Considering the baseline models with features derived from TCR-inferred HLA types, the most predictive features for HIV were alleles associated with ancestry: alleles common in people of European descent were negatively predictive, and alleles enriched in African populations were positively predictive (Supplementary Fig. 4). None of these HLA alleles has been linked to HIV susceptibility, and the fact that most HIV repertoires in this study were derived from subjects with African ancestry indicates that the learned signal reflects the populations sampled in each study rather than disease biology. The distinction between disease-specific and confounding signals can be more difficult if the covariate has an impact on the disease, such as treatments. This is exemplified on the Mal-ID lupus cohorts, which are confounded by prior treatment. Here, healthy repertoires from the batch with pre-treated lupus patients received higher lupus scores than those from healthy-only batches, which indicates that batch-related signals were used as a shortcut by the model and the lower within-batch performance is not necessarily a sign that the treatment removed lupus-specific repertoire features (Fig. 4B).

Many autoimmune disorders have known HLA associations^39^, and in T1D, HLA class II haplotypes are the main genetic risk factor^37,38^. In such cases, the study design can turn this genetic risk into a shortcut. In the independent T1D cohort^11^, retraining the models on data from a single sequencing protocol yielded up to 0.82 AUC (Fig. 7). After regressing out the predictive signal that can be explained by HLA type, the models reached only 0.47–0.62 AUC (Supplementary Fig. 11). The strength of this HLA shortcut likely results from the study design: To mirror the prediction setting of the Mal-ID study, we trained the models on T1D patients and healthy subjects that were not relatives of the patients. The original T1D prediction study^11^ included also first- and second-degree relatives, who likely share HLA risk alleles with them, reducing the opportunities for shortcut learning. The clinically relevant question is whether repertoire-based predictors add additional value; as in our evaluation, they did not contribute beyond HLA risk and age (Supplementary Fig. 11).

We tested whether the classifiers generalize to external cohorts despite the instances of shortcut learning. On the longitudinal COVID-19 cohort from Milighetti et al.^56^, the models performed close to chance (Fig. 5A). In contrast, counting previously described COVID-19-enriched^60^ TCRs separated COVID-19 from healthy repertoires with 0.92 AUC (Fig. 5A). These TCRs also reached 0.83 AUC on the Mal-ID training data, indicating a transferable disease-specific signal that the three machine learning models did not capture (Fig. 5A). On the T1D cohort, sequenced from genomic DNA rather than cDNA, the three Mal-ID models performed at chance, which may reflect protocol differences as well as biological differences between cell populations in the abundance of receptor-encoding RNA and DNA molecules (Supplementary Fig. 10). On the external BCR lupus cohort, generated with a library preparation protocol similar to the training data, Mal-ID model 3 reached 0.83 AUC, comparable to the performance on the original dataset (Fig. 6A).

While the evaluation on the independent lupus BCR cohort showed evidence for a transferable signal in the binary disease vs. healthy prediction task, the multi-class accuracy was 42% for model 3 and 60% for the metamodel (Fig. 6B). On the other independent cohorts, the multi-class accuracy was even lower. The weak multi-class performance suggests that the models also learn unspecific patterns of immune perturbation rather than disease-specific receptors. This is supported by the fact that the Healthy/Background output of the BCR metamodel (0.96 AUC) and the COVID-19 output (0.84 AUC) separate lupus from healthy repertoires at least as well as the lupus output (0.80 AUC) in the external evaluation (Fig. 6A). Antigen-driven oligoclonal expansion reduces repertoire diversity across many conditions^66,67^, so an unspecific disease profile might be easier to learn than a specific diagnosis, while differentiating between diseases is the clinically relevant task.

This study has several limitations. Independent BCR repertoires generated with a comparable protocol as the training dataset are rare. The external lupus BCR cohort^57^ was small, with 5 patients and 7 controls, and itself consisted of batches that confounded the disease label. The patient characteristics of the independent COVID-19 TCR cohort mostly comprised mild or asymptomatic cases, while the training cohort consisted of hospitalized patients. It is challenging to fully disentangle technical from other confounding and from disease-related signals, and this is also the case for our baseline model evaluations. HLA predictions could also be affected by technical biases, for example, allowing more accurate HLA prediction in more deeply sequenced TCR repertoires. While systematic differences in V-gene usage are likely caused by technical biases such as primer amplification differences and rare V-gene dropout due to low sequencing depth, they can also contain disease-specific signals, limiting the interpretation of the baselines as only capturing dataset biases. Resampling repertoires to similar sequencing depth across batches could show how much of the observed batch effects arise from differences in sequencing depth. Finally, we did not investigate past infections, which shape the immune repertoire and might also act as a confounder.

Our analysis also shows the difficulty of disentangling confounding signals from true disease-specific signals and underscores the need for well-designed benchmark repertoire datasets that can be used to train and evaluate diagnostic classifiers. Patient samples for the different disease labels should be mixed within each batch to avoid confounding batches with disease states and thus avoid shortcut learning opportunities. Factors like age, sex, and ancestry should ideally be matched between disease and healthy groups, so that classifiers will capture signals associated with the disease rather than other phenotypical or demographic differences. The most comprehensive datasets comprise single-disease patients versus healthy controls. Much rarer are studies with multiple similar diseases side-by-side, which would be the most interesting clinical application case for AIRR diagnostics. A promising future area would be an unbiased dataset that includes patients with fever of unknown origin (FUO), where current practice involves diagnosis by exclusion, as there are many possible underlying conditions.

Besides the experimental design considerations, we recommend routinely applying the straight-forward techniques outlined in this paper. A data projection to identify the largest sources of variation, as done here with a PCA on V-gene usage, is commonplace in other fields, such as transcriptomics and proteomics^63–65^. This quality assessment can be performed on every immune repertoire dataset, and will immediately identify outliers and clear biases. In addition, including baseline classifiers, trained on general repertoire properties or TCR-inferred HLA features can reveal biases in the dataset that were missed in the unsupervised analysis. Counting well-characterized disease-related immune receptors in repertoires can serve as baseline and such receptors can be used as a validation of learned patterns in predictors that operate on the receptor level. Besides the baselines that operate on the immune repertoires, demographic covariates and other metadata such as HLA typing should be used to construct a baseline for estimating which signal the immune repertoires provide on top of the covariates. When considering integrated datasets with repertoires from several studies, within-batch evaluations should be performed as they reveal instances of shortcut learning based on study design-related or technical biases. Samples should also be checked for cross-sample contamination, which can create spurious shared receptors, and highly overlapping repertoires can be a source of data leakage in downstream model training and evaluation. To make such checks routine, we provide vAIRRify, available at (https://github.com/vincentvandeuren/vairrify), a Python package implementing the analyses for detecting data biases in immune repertoires and for training basic classifiers as described here in a single workflow.

Despite revealing the strong impact of confounding signals, our results also show that disease signals in immune repertoires can be detected and can transfer to independent cohorts. Previously described COVID-19-enriched^58–60^ TCRs separated COVID-19 from healthy repertoires in an independent cohort and tracked the course of infection. Turning these signals into reliable diagnostics requires evaluation procedures that can disentangle disease-related features from confounders, which the vAIRRify package implements for easy evaluation. Finally, well-designed benchmark datasets and blinded challenges such as AIRR-ML-25^68^ are an important step towards developing robust models and independently evaluating their performance, as a basis for clinical translation.

## Methods

### Datasets

The processed dataset from the Zaslavsky et al.^7^ study was downloaded from the Synapse platform using the accession ID ‘syn61987835’, and formatted according to the specifications of the original study. For subjects with several samples or sequencing runs, the same selection as in the original study was performed. Duplicate clonotypes (defined as combination of v_call, junction_nt, and j_call) were merged into a single clonotype with combined frequencies for the baseline classifiers. Replication of the original results was performed with the data as is.

The preprocessed T1D TCR dataset from the Rawat et al.^11^ study was retrieved from the AIRR data commons^69^ using the iReceptor gateway^70^. A processing step was applied to remove samples with abnormally high overlap. In this instance, any sample pairs for which the top 250 clones sharing >= 50 clones with a positive Spearman correlation across their duplicate counts were assumed to be the result of contamination and removed from processing. This resulted in the removal of 6 sample pairs; hence excluding patients ‘2457’, ‘1312’, ‘594’, ‘1830’, ‘957’, ‘3727’, ‘4074’, ‘045-355’, ‘045-357’, ‘1832’, ‘2203’, and ‘4018’.

We selected Cohort 1, since it contained both T1D patients and healthy controls, and excluded first-degree and second-degree relatives from the analysis, to generate a similar prediction setting as used in the Mal-ID^7^ study. For retraining and evaluating several disease prediction models on the T1D cohort, 20% of repertoires were excluded as a test set using stratified random sampling based on HLA class II haplotypes associated with T1D. For this, the high-risk HLA groups DR3 and DR4 were defined as described in literature^37,38^, and the combinations of their homozygous or heterozygous presence were used as categories for the stratification.

The external Systemic Lupus Erythematosus (SLE) dataset was previously published in Bashford-Rogers et al^57^. The assembled sequences in fasta format were shared by the authors and processed with nf-core/airrflow^71^ v5.0.0 to perform V(D)J gene assignment using IgBLAST^72^ with the IMGT reference^73^ database. The SCOPer^74,75^ package from the Immcantation Framework was used to infer B cell clonal relationships by partitioning BCRs according to the same V gene, J gene, and junction length, and performing hierarchical clustering on the CDR3 nucleotide sequence with a length-normalized Hamming distance threshold of 0.1^76^. Only healthy controls and lupus patients at time points before treatment were included in this analysis, and repertoires for which the isotype could be retrieved, as required by the Mal-ID model. The subject IDs included in the analysis were ‘253’, ‘303’, ‘302’, ‘251’, ‘241’, ‘C516’, ‘C15’, ‘C514’, ‘C25’, ‘C507’, ‘C527’, and ‘C8’.

The independent dataset of TCR repertoires from the longitudinal COVID-19 study was published by Milighetti et al.^56^ The processed repertoires were downloaded using the instructions in the repository linked in the publication: github.com/innate2adaptive/CovidsortiumTCRExpanded/. Mal-ID expects as input the full VDJ sequences for internally re-assigning V and J genes with IgBLAST. Since the full sequences were not available in the processed repertoires, Stitchr^77^ was used to combine the provided CDR3 sequences and V/J gene assignments to obtain full-length sequences for use as input to Mal-ID. The metadata specifying the time points of positive PCR tests was extracted from Supplementary Figure S1 of the publication by Milighetti et al.^56^

### V-gene usage Principal Component Analysis (PCA) and Principal Variance Component Analysis (PVCA)

V-gene counts for the BCR heavy chain sequences and TCR beta chain sequences were obtained from the synapse datasets shared by Zaslavsky et al.^7^ A single clonal representative was used to compute the V-gene counts. V-gene counts were log1p-transformed, L2-normalized, and scaled prior to principal component analysis (PCA). The PCA was performed in Python 3.12 with scikit-learn^78^ v1.7.2. The principal variance component analysis (PVCA) was performed in R v4.5.1 with the *pvca* package downloaded from github.com/dleelab/pvca. Age was discretized in intervals [0-9, 10-19, 20-29, 30-39, 40-49, 50-59, 60-69, 70+] prior to PVCA.

### Baseline machine learning

A basic machine learning classifier was built solely using general repertoire properties as features to assess its disease classification performance on the retrieved datasets. The underlying architecture was a random forest, as this is highly flexible with regards to input type, and robust against outliers.

The following features were included for each sample. We quantified the total number of unique clonotypes, and the usage of individual V and J genes as the frequency of clonotypes with that gene. Furthermore, for each V-J combination, we quantified the log-fold change of the V-J pairing relative to the frequency expected under independent marginal usage of V and J genes. For each junction sequence, likely germline-encoded nucleotides were identified based on the provided V- and J-alleles. For the D-gene, the longest possible D-segment match was assumed. From these annotations, we inferred the likely number of exonuclease deletions (trims), and untemplated (N) nucleotide insertions at each junction boundary, as well as their combined totals, as implemented in the vAIRRify package. We then computed the mean, standard deviation, skewness and kurtosis of the distribution of these counts.

The HLA status of each patient was inferred from the TCR repertoire using the method described in ElAbd et al^35^, as reimplemented in the vAIRRify package. To obtain the frequencies for specific alleles, the Allele Frequency Net Database (AFND)^79^ was consulted, averaging allele frequency over European and African populations with at least 50 typed individuals, weighting populations by number of individuals typed. Carrier frequency was then computed from allele frequency f as 1-(1-f)^2^.

A baseline random forest model (400 trees, class_weight=’balanced subsample’) was trained with scikit-learn v1.8.0, using the identical 3-fold cross validation splits as in the original publication. No further hyperparameter tuning was used. Model performance was measured as the ROC AUC and mean average precision on the out-of-fold prediction scores. To gain insight into which features attributed to the model scores, we used shapley additive explanations using TreeExplainer from the SHAP package v0.48.0^80^.

### COVID-19 TCR signatures

A list of COVID-19-enriched TCR beta chains was previously published by Pogorelyy et al.^60^ These TCRs defined the COVID-19 TCR beta signature, which was applied to the Milighetti et al.^56^ and the Mal-ID^7^ TCR datasets. This was done by counting the TCRs in the repertoires that had matching V/J genes and matching junction amino acid sequences. Sequencing depth differences were accounted for by counting template matches and then normalizing to templates per million.

For COVID-19 enriched TCR alpha chains, a signature defined by the TRAV35 and TRAJ42 genes and the junction sequence motif CAxxNYGGSQGNLIF has been identified in previous work^58,59^. Analogously to the beta chain signature, repertoire-level COVID-19 scores on the Milighetti et al.^56^ cohort were obtained by counting TCR alpha templates with matching V/J genes and matching junction sequence, followed by normalization to templates per million.

### Reproducing and applying Mal-ID

The code for the August 2024 release of the Mal-ID model was downloaded from the official Github repository https://github.com/maximz/malid. To install, train, and evaluate the Mal-ID models, the steps described in the readme file were followed. As a trained version of Mal-ID has not been provided by the authors, we re-trained it on the dataset obtained from synapse and verified that we get the same BCR+TCR metamodel performance for all diagnoses within a range of 0.01 AUC difference as reported in the supplementary Figure S4 of the Mal-ID publication.

The repertoires of the independent lupus and COVID-19 cohorts were processed according to the instructions given in the readme for the AIRR format. The TCR repertoires from the independent T1D cohort were processed according to the instructions for the Adaptive ImmuneAccess TCR format. For this, the repertoire file from iReceptor Gateway was processed to conform to the expected format and non-productive sequences were filtered out. For retraining Mal-ID on the T1D cohort, the default Mal-ID configuration values for a leave-cohort-out evaluation on Adaptive ImmuneAccess data were used. The 20% test dataset of the T1D cohort was defined as the leave-out cohort and the remaining 80% of the dataset was used by Mal-ID for training and validation.

## Code availability

The vAIRRify package is available at https://github.com/vincentvandeuren/vairrify with documentation at https://vincentvandeuren.github.io/vairrify/. The code for all analyses and figures is available at https://github.com/bmds-tue/airr_shortcut_learning.

## Acknowledgements

The authors acknowledge funding from the following entities:

Research Foundation Flanders (FWO) [1SH6624N to V.V.D.]

National Institutes of Allergy and Infectious Diseases of the National Institutes of Health (NIAID NIHA) [U01AI184647 to G.G.]

J.S. was supported by the Tandem project (G.G. and M.C.K.) of the Hertie Institute for Clinical Brain Research Tübingen.

This work was supported by Deutsche Forschungsgemeinschaft (DFG) under grant number 501875662 (NFDI4Immuno).

This research used compute resources at the Tübingen Machine Learning Cloud, DFG FKZ INST 37/1057-1 FUGG.

The authors wish to thank Zaslavsky et al. for making their data and code publicly available, and iReceptor for hosting the Rawat et al. T1D dataset, as well as Milighetti et al. and Bashford-Rogers et al. for making available the COVID-19 and lupus datasets, which made this study possible.

## Supplementary figures

**Supplementary Figure 1.**
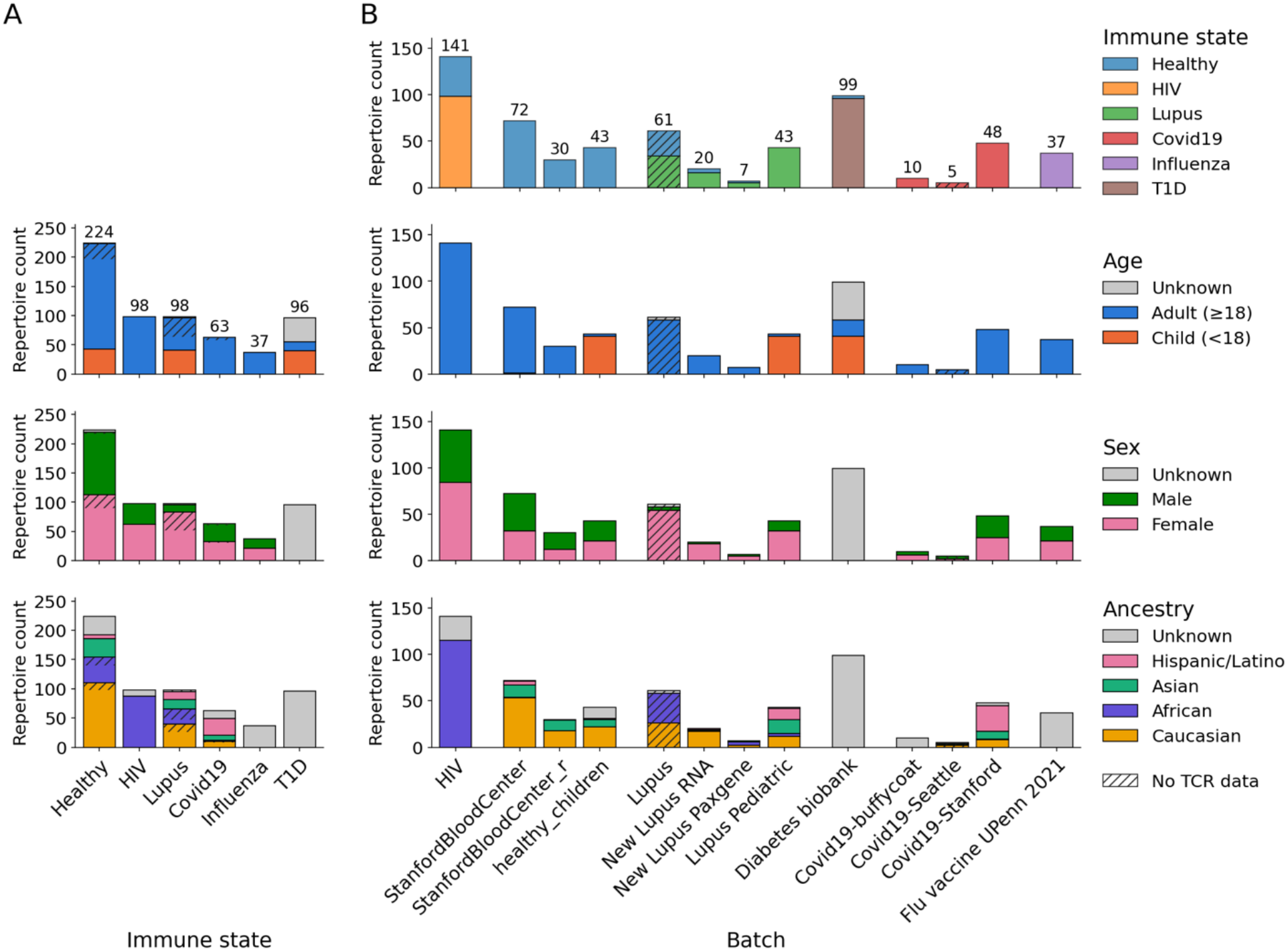
Repertoires in the Mal-ID dataset by immune state and batch. **A.** Number of repertoires per immune state, split by age group, sex and ancestry. **B.** Number of repertoires per batch (dataset source), split by immune state (top row) and by the demographic variables. Numbers above the bars are the total repertoires. Hatched sections are repertoires with BCR data only.

**Supplementary Figure 2.**
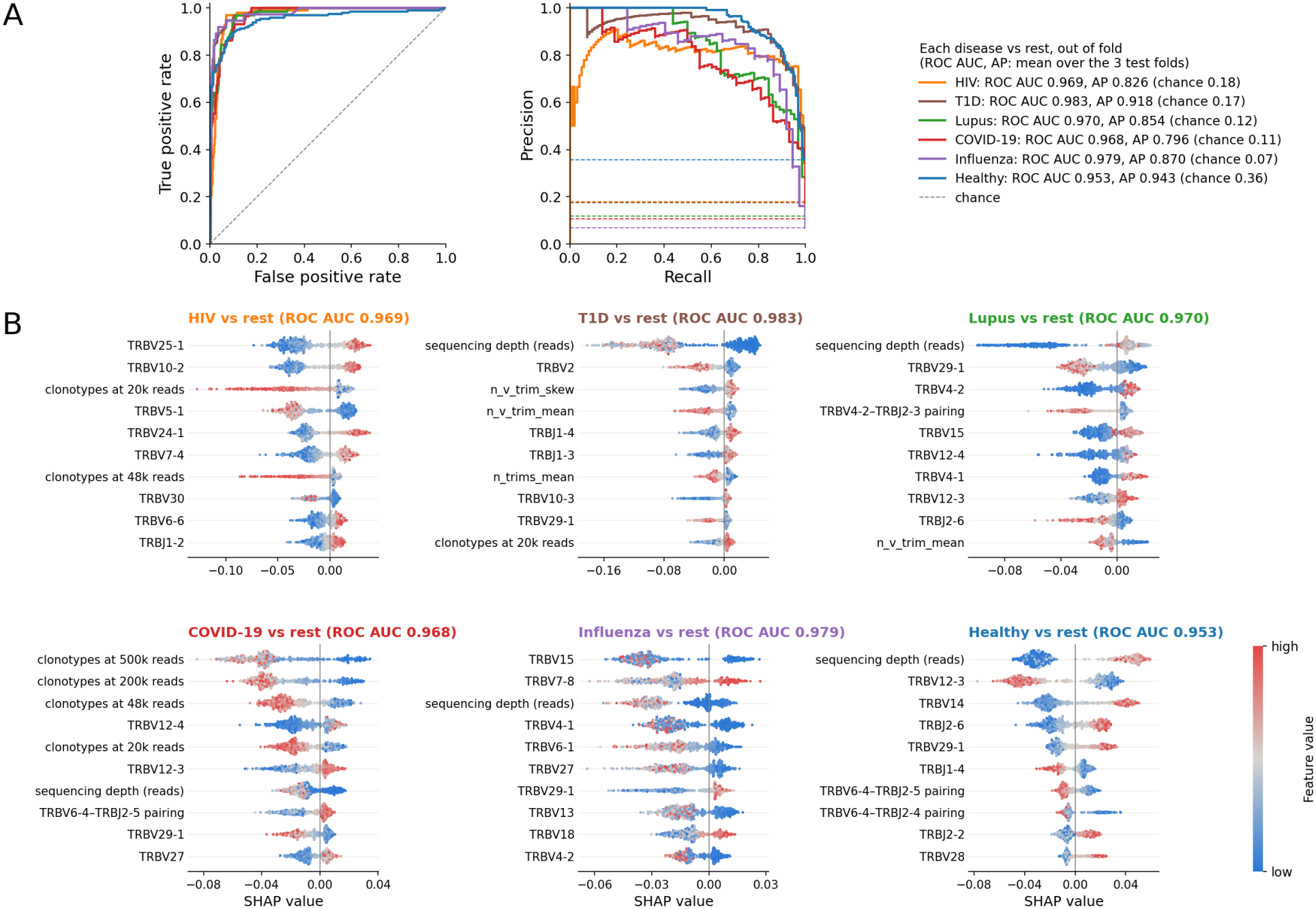
Disease prediction from general repertoire properties. **A.** ROC curves (left) and Precision-Recall curves (right) for random forest classifiers predicting each disease vs. rest. The model was trained on general repertoire properties. **B.** The out-of-fold (OOF) SHAP summary plot, for the top 10 most important features (ranked top to bottom). Each point represents an individual sample, with positive SHAP values indicating a contribution of that feature toward classification of the positive (disease) class and negative values indicating a contribution toward the negative class. Point color encodes the relative magnitude of each feature value, normalized per feature, with red and blue denoting high and low values, respectively.

**Supplementary Figure 3.**
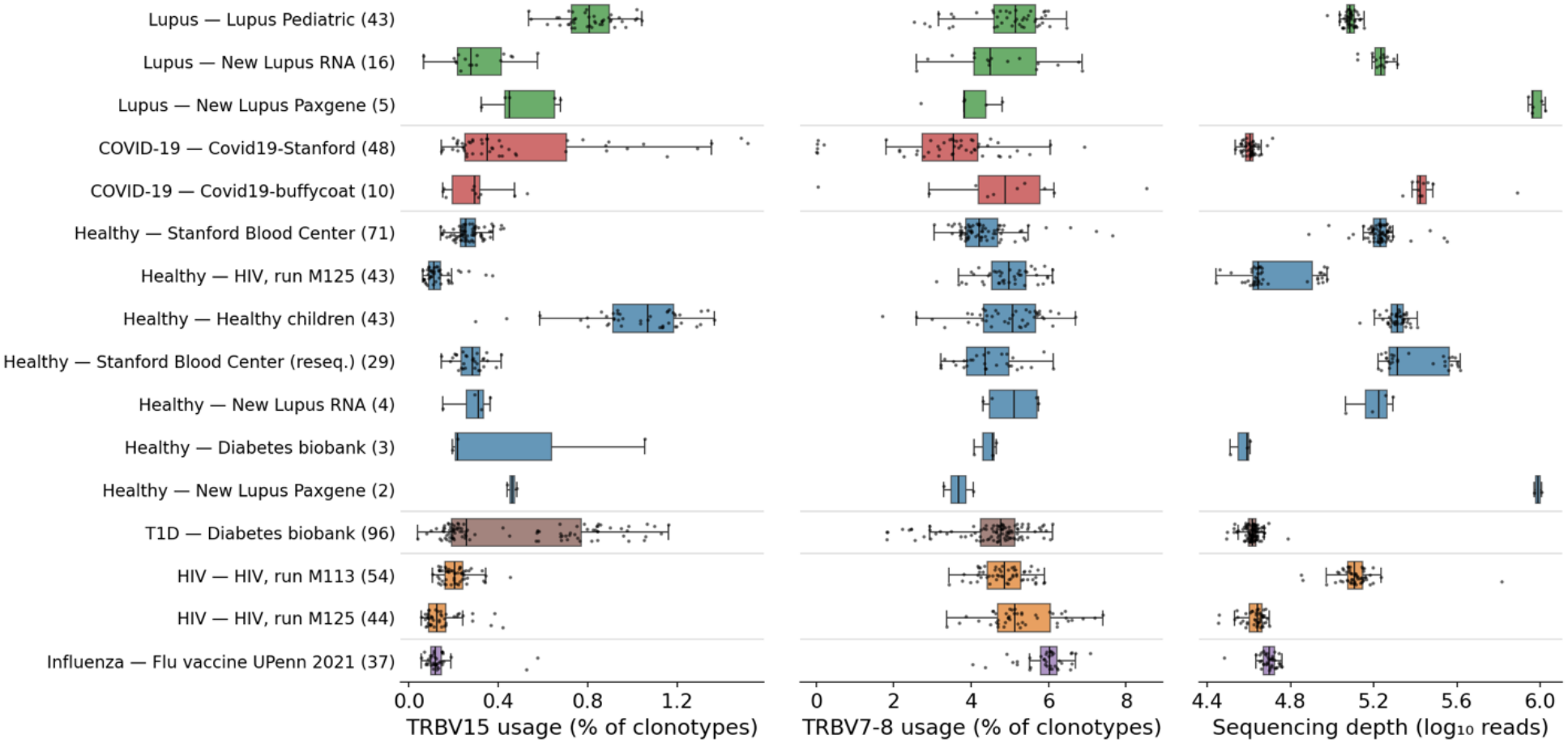
**Feature value distribution for the most important features for Influenza vaccination prediction**. For the general repertoire properties baseline, the three features with highest mean absolute out-of-fold SHAP values were selected. Their distributions are plotted per disease and batch, and colored by disease.

**Supplementary Figure 4.**
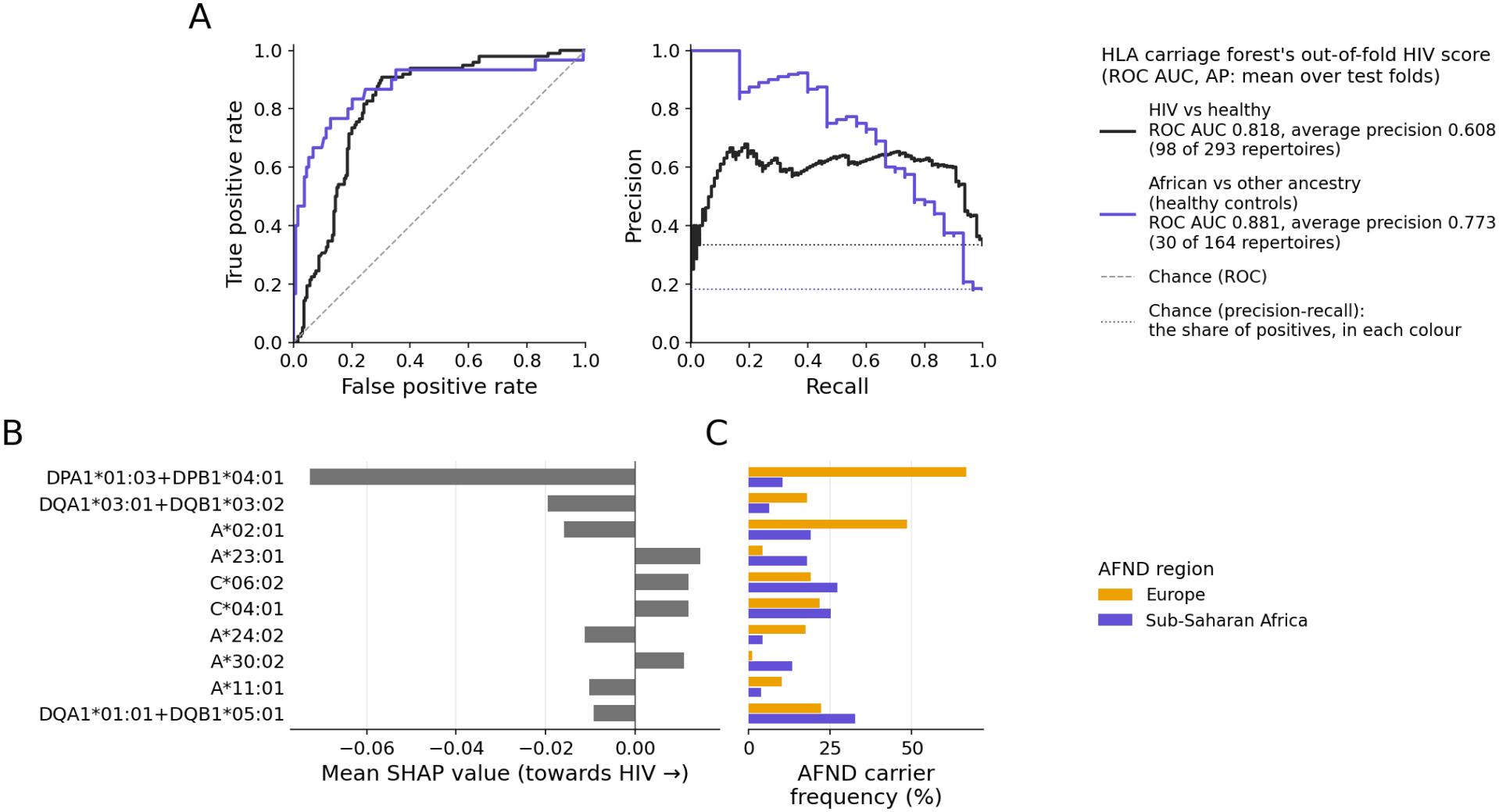
HIV prediction from HLA-associated TCRs via ancestry. A random forest was trained on the HLA allele scores inferred from each TRB repertoire by TCR2HLA^35^, aiming to separate HIV (n=95) vs rest. **A.** Area Under the Receiver Operating Characteristic Curve (ROC AUC, left) and Precision-Recall curve values (right) curves for out-of-fold HIV prediction. **B.** Feature attribution analysis showing the ten most important HLA features, as determined by their |SHAP| over the out-of-fold repertoires. The |SHAP| carries the sign of the correlation to the HIV label, so positive values push prediction towards HIV, and negative values away from HIV. **C**. Each feature’s carrier frequency in the Allele Frequency Net Database (AFND)^79^, grouped by world region. As HLA DPA coverage is sparse, for DPA+DPB features, the frequency of the DPB chain is shown.

**Supplementary Figure 5.**
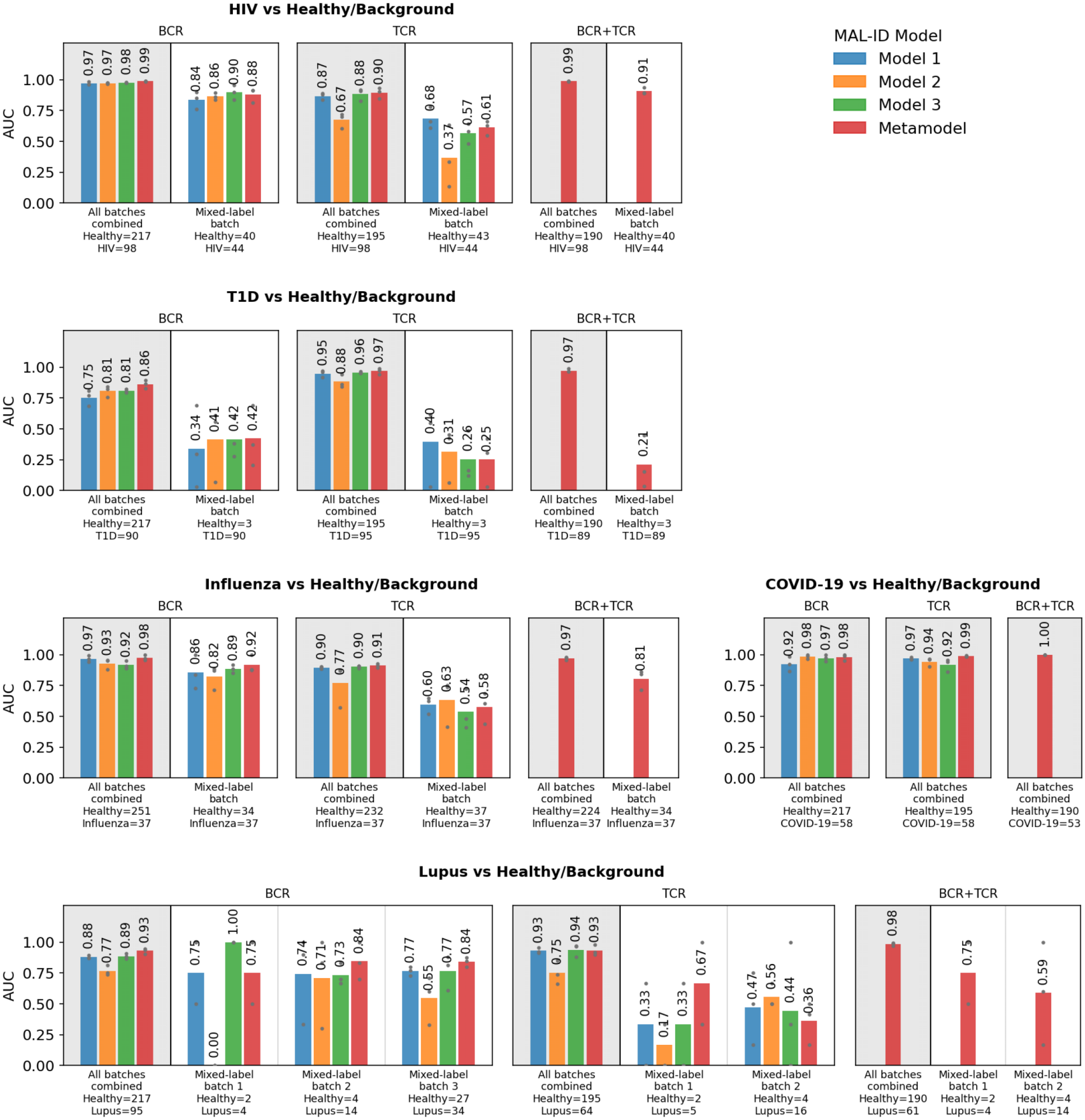
Within-batch classification performance. Model 1-3 and metamodel test performance in the disease vs. healthy setting on all batches combined (grey background) and within batches (white background) if there are mixed-label batches for the respective disease. Bars show the ROC AUC average over three folds, with dots showing per-fold ROC AUC.

**Supplementary Figure 6:**
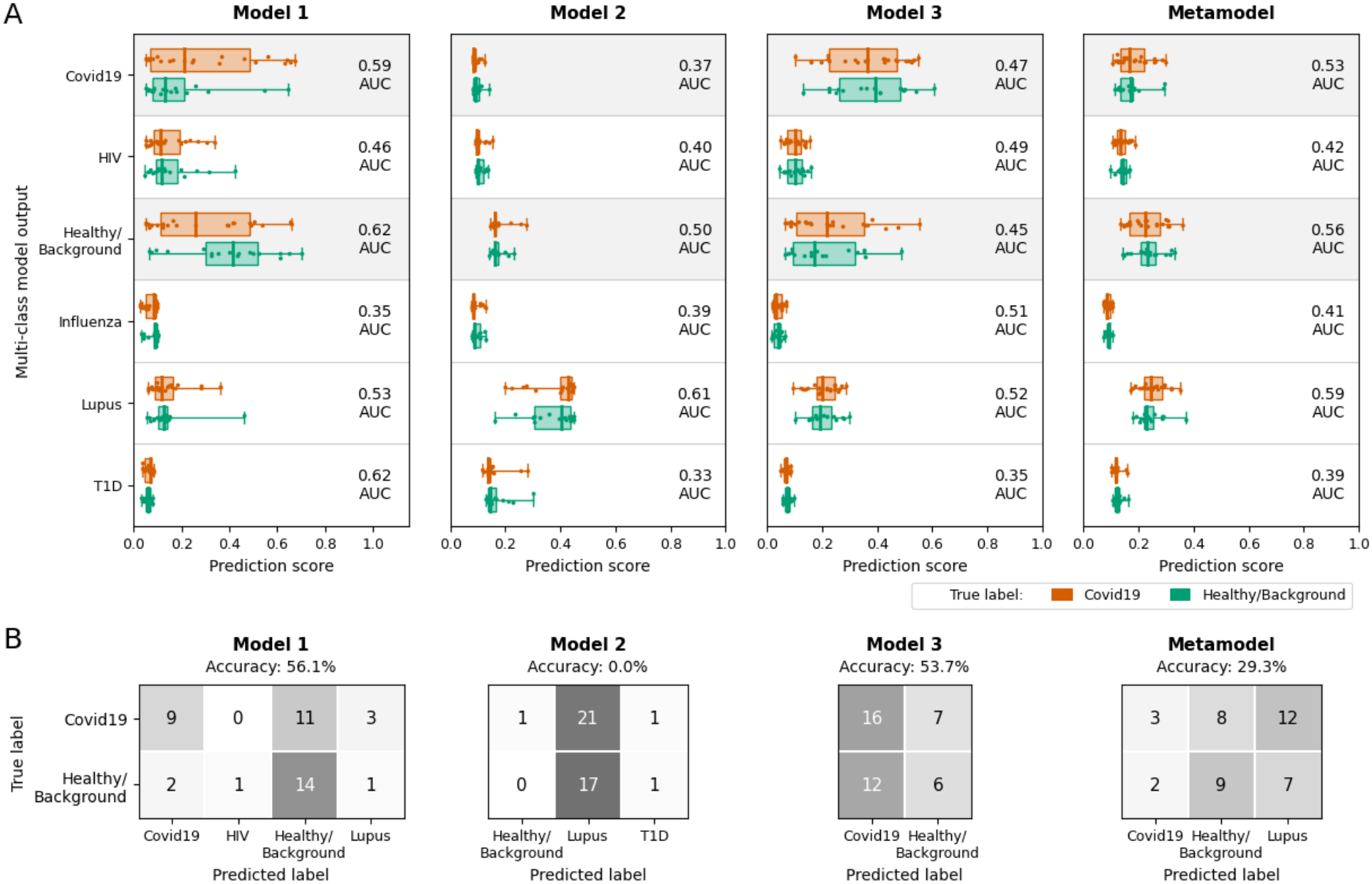
**Evaluation of the three Mal-ID models and the metamodel on the independent COVID-19 TCR cohort by Milighetti et al.**^56^ **A.** Distribution of model prediction scores. As Mal-ID is a multi-class model, each repertoire is scored for each of the six Mal-ID output classes (rows). The scores in grey-shaded rows match the semantics of a COVID-19 vs. healthy predictor. **B.** Confusion matrices obtained by taking the class with maximum score for each repertoire.

**Supplementary Figure 7:**
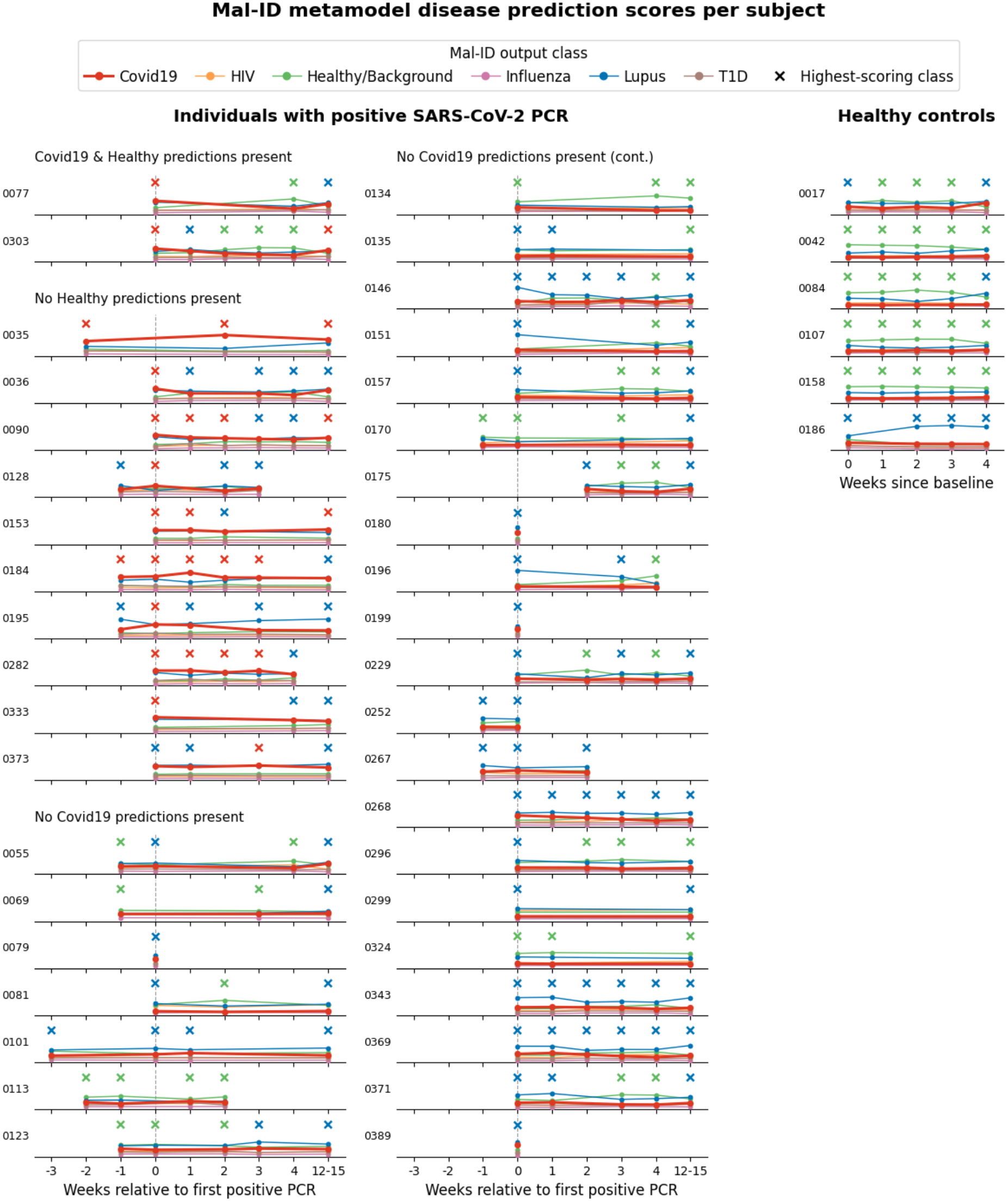
**Per-subject Mal-ID metamodel prediction scores (lines) and disease class label assignments (x) on the longitudinal COVID-19 cohort by Milighetti et al.**^56^ The first two columns show individuals that have at least one positive PCR and the third column shows the healthy controls. Individuals with positive PCR are grouped by whether they got assigned COVID-19 or Healthy labels in some of their longitudinal samples. Missing class label annotation indicates that there was no sample available at the respective time point.

**Supplementary Figure 8:**
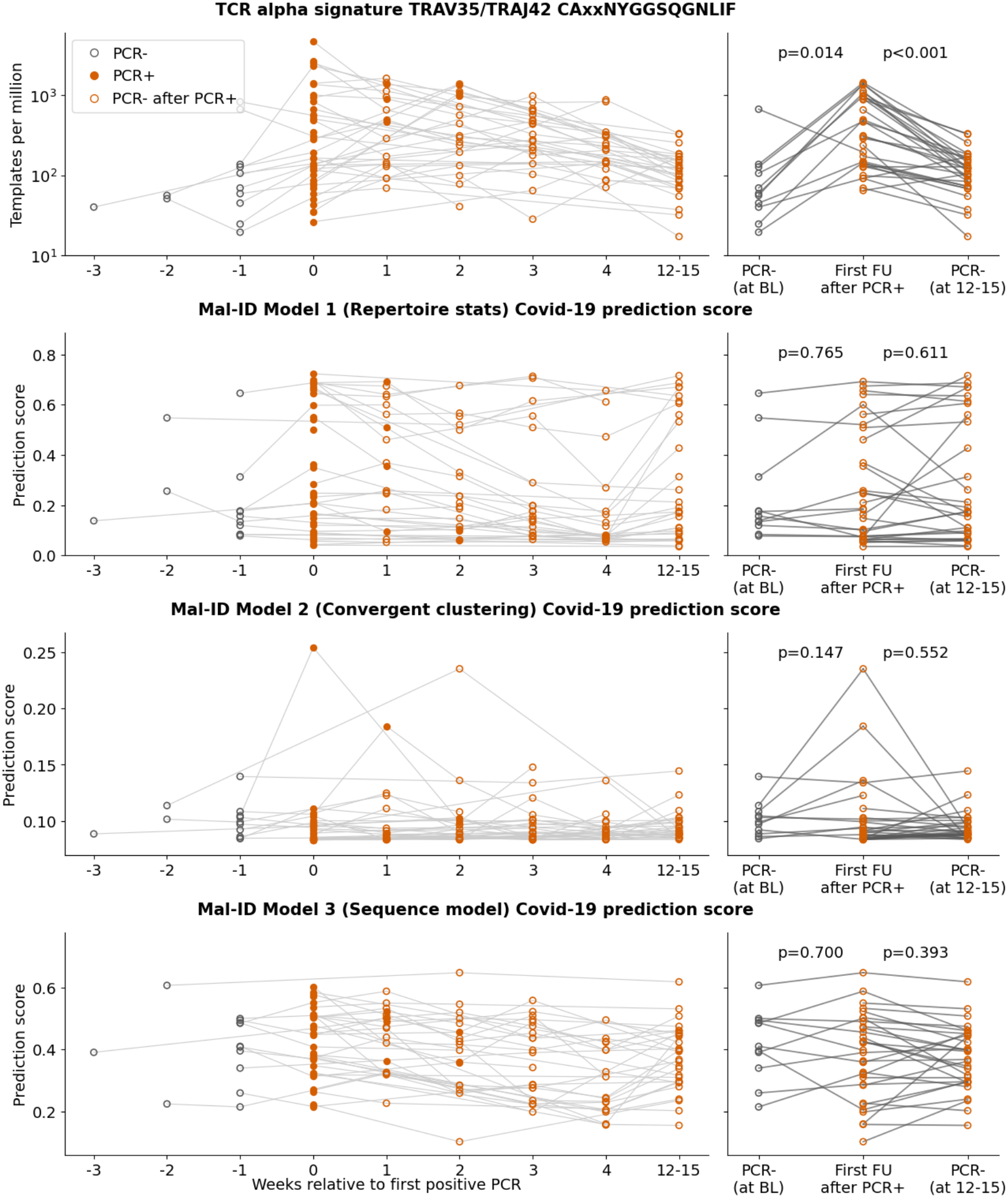
**Evaluation of COVID-19 scores on the longitudinal COVID-19 cohort by Milighetti et al.**^56^ The COVID-19 scores were obtained by counting TCRs matching a COVID-19 signature in the alpha chain^58,59^ (first row) and by selecting the COVID-19 prediction scores of the three TCR Mal-ID models (remaining three rows). The left side shows COVID-19 score trajectories over time. The right plots contain a selection of samples that allow for a statistical analysis of a per-subject increase in COVID-19 markers from a PCR-negative state at baseline (BL) to an infected state at a follow-up (FU) time point (n=11 pairs) and a decrease from the infected to the recovered state after 12-15 weeks (n=30 pairs). P-values obtained using a two-sided Wilcoxon-signed-rank test.

**Supplementary Figure 9:**
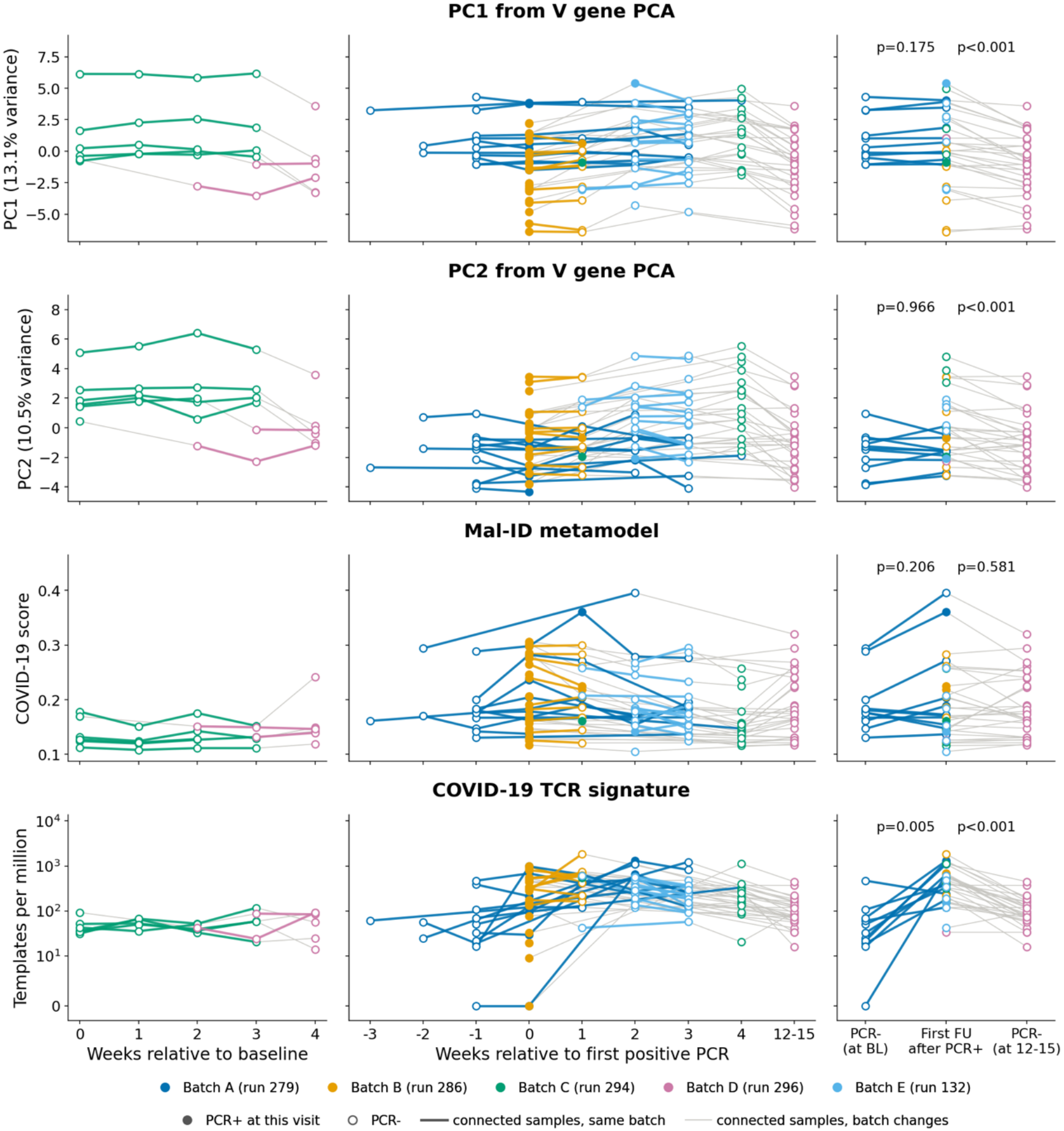
**Batch effect analysis for the COVID-19 cohort from Milighetti et al.**^56^ Trajectories of the first two principal component values of a V-gene usage PCA, the Mal-ID metamodel COVID-19 scores, and the frequency of COVID-19 enriched TCRs from Pogorelyy et al.^60^ (TCR signature) are shown, colored by batch. The left column shows subjects that stayed PCR-, the middle column shows the subjects that had at least one PCR+ test, and the right column shows selected time points that allow pairwise testing for an increase and decrease pattern in the scores. The left column shows a potential batch effect-related pattern of decreasing values in PC1 and PC2 from week 3 to 4 after the baseline (grey lines). In the COVID-19 TCR signature, this pattern is not visible, suggesting that the signature is not affected by the potential batch effect and that the observed rise and decrease of matches with this signature over the course of a COVID-19 disease is biologically meaningful.

**Supplementary Figure 10:**
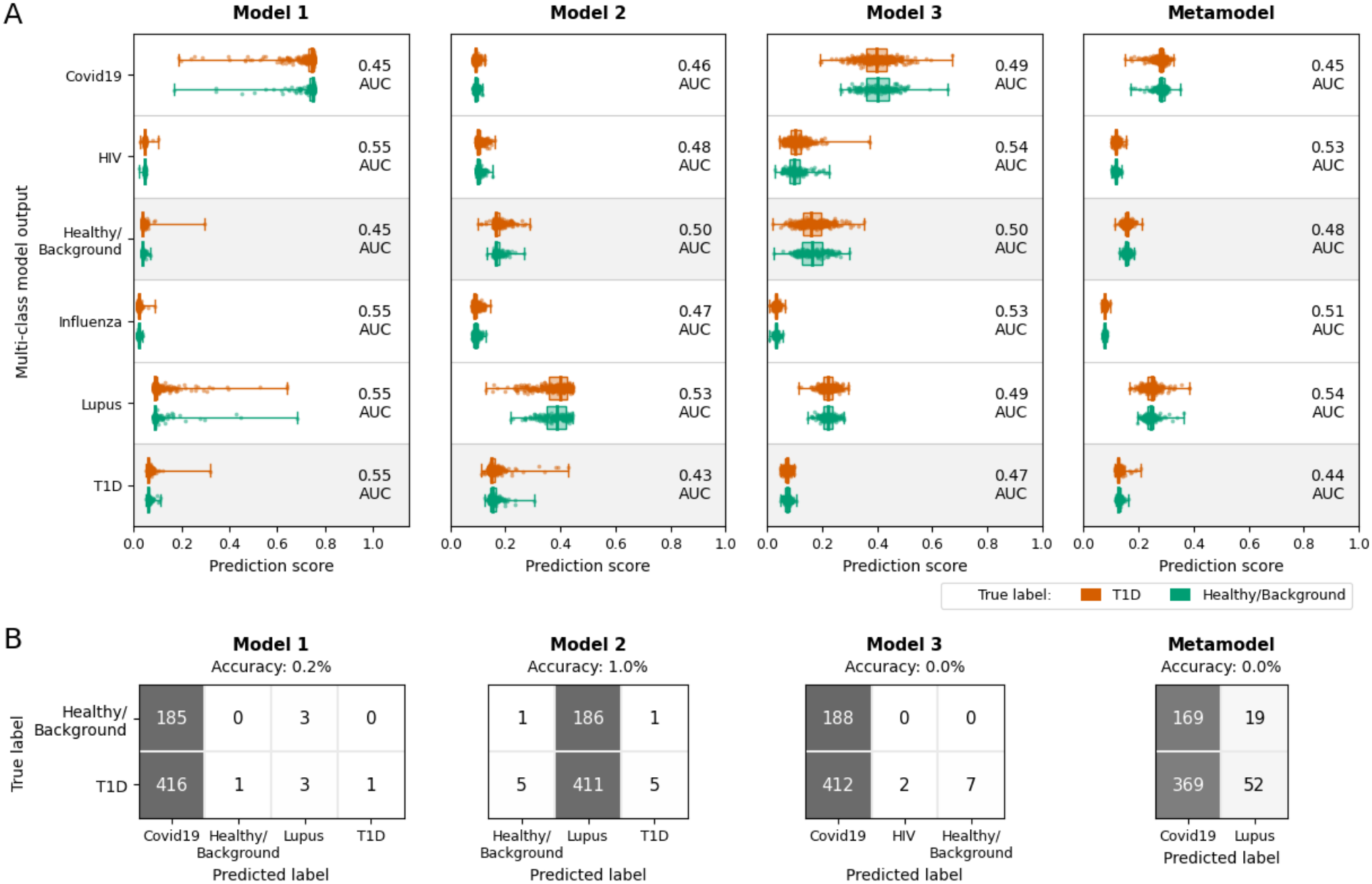
Evaluation of the three Mal-ID models and the Mal-ID metamodel on an independent T1D cohort. **A.** Distribution of model prediction scores. Each repertoire is scored for each of the six Mal-ID prediction classes (rows). The prediction scores in grey-shaded rows allow computing a T1D vs. healthy ROC AUC. **B.** Confusion matrices obtained by taking the class with maximum prediction score for each repertoire.

**Supplementary Figure 11:**
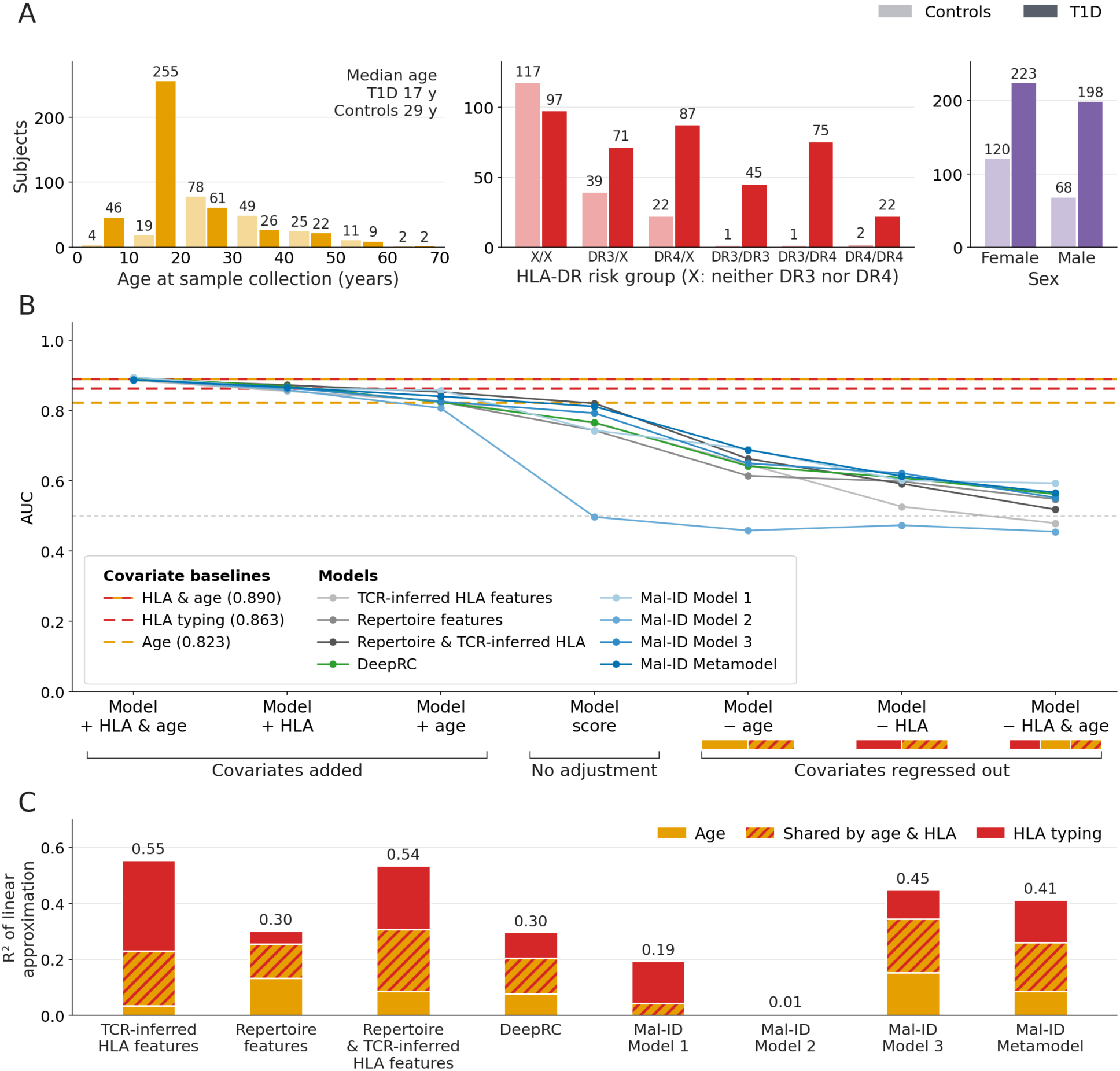
**Analysis of covariates and disease predictors on the Rawat et al.**^11^ **T1D cohort. A.** Age, HLA-DR risk groups^37,38^ and sex across the whole cohort (421 T1D, 188 controls). Light bars are controls and dark bars are T1D. The HLA-DR panel leaves out 30 subjects that have no HLA typing. X means neither DR3 nor DR4. **B.** Performance on the test set (AUC) of each model under three conditions: **Covariates added (left):** logistic regression on the model score together with the HLA typing score, age, or both. **No adjustment (center):** the model score alone. **Covariates regressed out (right):** performance of the model with HLA typing, age, or both regressed out. **C.** Proportion of each repertoire model’s test-set score that can be linearly explained by age and the HLA typing score. R² comes from an ordinary least squares regression of the score on the covariates. Each bar is split into the share unique to each covariate, and what the covariates explain jointly (striped). The covariate sex was not included because it did not contribute more than 0.03 R² to any model. See Supplementary Note 1 for details.

## Supplementary notes

### Supplementary Note 1: Estimating covariates’ contribution to T1D predictions

To estimate the impact of age and HLA genotype on TCR repertoire-based T1D predictors, linear models were fitted to their T1D prediction scores. For a test subject *i*, the model’s prediction score is denoted as *s_i_* ∈ (0, 1) and the ground truth T1D labels as *y_i_* ∈ {0,1}. Let *a_i_* be the age of the subject and the HLA typing score ℎ*_i_* ∈ (0, 1), which is defined as follows.

#### HLA typing score

The metadata provided HLA typing information in the four-digit resolution for the loci HLA-A, -B, -C, -DRB1, -DQA1, -DQB1, -DPA1, and -DPB1. This resulted in a set of 226 unique allele names, allowing per-subject representations with a vector of length 226 with ones at positions corresponding to alleles that are carried by the subjects and zeros otherwise. This feature representation does not differentiate between homozygous or heterozygous alleles. Random forests were then trained on these features using the training split, with the same settings as the random forest baselines. The HLA typing score ℎ*_i_* was then defined as the mean random forest prediction over 20 random seeds.

#### Variance explained

To obtain an estimate of the degree to which covariates can linearly explain the variance in repertoire model prediction scores, ordinary least squares (OLS) models were fitted to the model’s prediction scores on all test subjects:

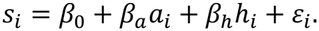

Here *β*_0_, *β_a_*, *β*_ℎ_ are regression coefficients and *ε_i_* is the error term. Let *R*^2^ be the coefficient of determination of this fit, and *R*^2^_-*a*_ and *R*^2^_-*h*_ that of the same regression without age or without the HLA typing score. The unique shares of explained variance of age and HLA are then Δ*R*^2^*_a_*=*R*^2^-*R*^2^_-*a*_ and Δ*R*^2^*_h_*=*R*^2^-*R*^2^_-*h*_. The share they explain jointly is *R*^2^-Δ*R*^2^*_a_*-Δ*R*^2^*_h_*.

For analyzing the impact of the covariates on the repertoire model’s test AUC values, the *covariates added* and the *covariates regressed out* settings were defined as below. To allow independent AUC evaluation and fitting linear models on the T1D test data at the same time, a 3-fold cross-validation on the test set was applied. This resulted in three AUC values for the hold-out sets. The cross-validation was repeated 100 times with different random splits and the mean over the 300 AUC values was reported as final number.

#### Covariates added

To estimate how the repertoire models’ signals can complement the signals encoded in the covariates, the AUC on an ensemble of repertoire scores and covariates is built. The input to the AUC computation is then the predicted probability of a logistic regression,

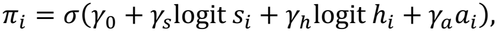

with coefficients *γ*_0_, *γ_s_*, *γ*_ℎ_, *γ_a_*. The two probabilities enter as log-odds with logit 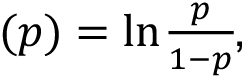 to match the semantics of the downstream sigmoid transformation *σ*(*x*) = 1/(1 + *e*^−*x*^) from the logistic regression. Age enters as linear feature. All features were standardized on the cross-validation training folds, and the fit was effectively unpenalized (inverse regularization strength *C* = 10^6^).

#### Covariates regressed out

Similarly, the signal in repertoire models that cannot be linearly explained by the covariates can be estimated by computing the AUC values on the residuals

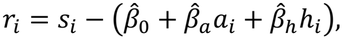

where *β̂*_0_, *β̂_a_*, *β̂*_ℎ_ are estimated by OLS models of the covariates fitted to the repertoire scores *s_i_* on the training folds in the 3-fold cross-validation.

#### Covariate baseline models

The covariate baselines could be defined with the help of *π_i_*. Removing the logit*s_i_* term gives the HLA typing & age baseline and further removing the HLA typing or the age term produces the age baseline and the HLA typing baseline models.

